# Conserved Neural Substrates of Pain Empathy with Species-Dependent Network Architecture in Humans and Macaques

**DOI:** 10.64898/2026.12.27.776931

**Authors:** Minghui Zhao, Chencan Ma, Zichen Wang, Lunhao Yu, Haoyun Deng, Yumeng Xin, Jianxiong Ruan, Jianhong Wang, Zhentao Zuo, Ning Liu

## Abstract

Whether the neural substrates of pain empathy are conserved across primates, and how their network organization differs across species, remain unresolved. Here, we used a controlled pain-observation paradigm to characterize behavioral and neural responses to conspecific pain in macaques, and compared the implicated cortical regions and their network organization with those in humans. Macaques preferentially attended to pain-related regions during painful compared with neutral conspecific events, a bias not observed for inanimate controls or reproduced by a model of bottom-up visual salience. Awake task-based functional magnetic resonance imaging identified cortical regions preferentially responsive to observed conspecific pain, including the anterior cingulate cortex (ACC), insula, primary somatosensory cortex, inferior parietal lobule (IPL), and premotor cortex (PM). These regions broadly corresponded to those identified in a meta-analysis of 22 human studies using comparable pain-observation paradigms. Functional and structural connectivity among these regions also showed similar patterns across species, with consistent findings across additional macaque cohorts. Despite these similarities, graph-theoretical analyses revealed species-related differences particularly in structural connectivity: the ACC and IPL showed greater structural network prominence than the insula and PM, respectively, in humans, whereas both relationships were reversed in macaques. The ACC–insula ordering was also reversed in structure–function coupling. These regional differences may shape how affective information about others and the consequences of observed actions are integrated during empathy. Our findings suggest that the evolutionary differentiation of empathy may involve selective changes in regional network roles within a conserved cortical framework.

## Introduction

Empathy encompasses the capacity to share and respond to others’ emotional states at varying levels of complexity [1]. By linking the states and needs of others to individuals’ responses, empathy contributes to parental care, affiliation, and prosocial motivation, thereby supporting social relationships in group-living species [2].

Empathy for pain provides a well-established experimental context for investigating the neural basis of empathy. Neuroimaging studies have implicated a distributed set of cortical regions in responses to others’ pain, consistently involving the anterior cingulate cortex (ACC) and insula and, depending on the paradigm, somatosensory and frontoparietal regions [3–5]. Patients with focal anterior insular lesions show impaired discrimination of others’ pain [6]. Beyond regional recruitment, learning-related changes in empathy for pain are associated with altered functional connectivity between the anterior insula and temporoparietal junction [7]. Together, these findings highlight the involvement of distributed cortical regions and their interactions in human empathy for pain. Although empathy-related behaviors have been documented in other primates [1, 8], the extent to which the neural substrates of human pain empathy are conserved, and how their network organization differs across species, remain unclear.

Macaques provide an important comparative model for addressing this question, given their evolutionary proximity to humans and complex social behavior [9, 10]. Field studies of wild Barbary macaques have documented affiliative responses to injured or dying conspecifics [11, 12]. Complementary laboratory studies have investigated social processes relevant to empathy. For example, in social decision-making tasks, macaques show preferences for rewarding others and avoiding aversive outcomes for their partners [13, 14]. Neural recordings during such tasks have revealed representations of others’ reward outcomes in the anterior cingulate gyrus and basolateral amygdala [15, 16], while ACC lesions impair the acquisition of prosocial preferences through vicarious reinforcement [17]. More recently, recordings from prefrontal and temporal cortical regions during natural social interactions have revealed neural responses to threats directed at the subject or its partner [18]. Despite these advances, how the macaque brain responds to observed conspecific pain, and whether the underlying cortical organization corresponds to that reported in humans, remain poorly understood.

Rodent studies have shown that an observer’s prior experience of pain can shape vicarious responses [19] and have identified ACC neurons responsive to both directly experienced and observed pain [20]. Extending paradigms involving experimentally induced pain from rodents to nonhuman primates raises additional ethical and welfare concerns [21]. Visual pain-observation paradigms offer an alternative and have been used to investigate behavioral and neural responses to others’ pain in humans [22–25], as well as behavioral responses in chimpanzees [26]. Yet such stimuli also convey sensory and social information beyond the pain-related event itself: macaque faces and gaze signal social status and threat [27, 28], while visible injury cues can influence attention [29]. Controlling for these potential confounds is therefore critical for interpreting behavioral and neural responses to observed conspecific pain.

Here, we investigated behavioral and neural responses to observed conspecific pain in rhesus macaques and examined their correspondence with those implicated in human pain empathy (Fig. 1). We developed a controlled visual paradigm based on familiar injection procedures to investigate macaques’ responses to observed conspecific pain without experimentally inducing pain. We characterized macaques’ gaze allocation and used a computational model to assess the contribution of bottom-up visual salience. Using awake task-based functional magnetic resonance imaging (fMRI), we identified a set of cortical regions recruited during pain observation and compared them with those identified in a meta-analysis of human studies employing comparable pain-observation paradigms. We then asked whether this cross-species correspondence extended beyond regional recruitment to structural and functional connectivity, and whether corresponding regions occupied similar positions within these networks. Our findings reveal a broadly conserved cortical and connectional framework for responses to others’ pain, alongside selective differentiation in regional network roles, particularly in structural connectivity.

**Fig. 1.**
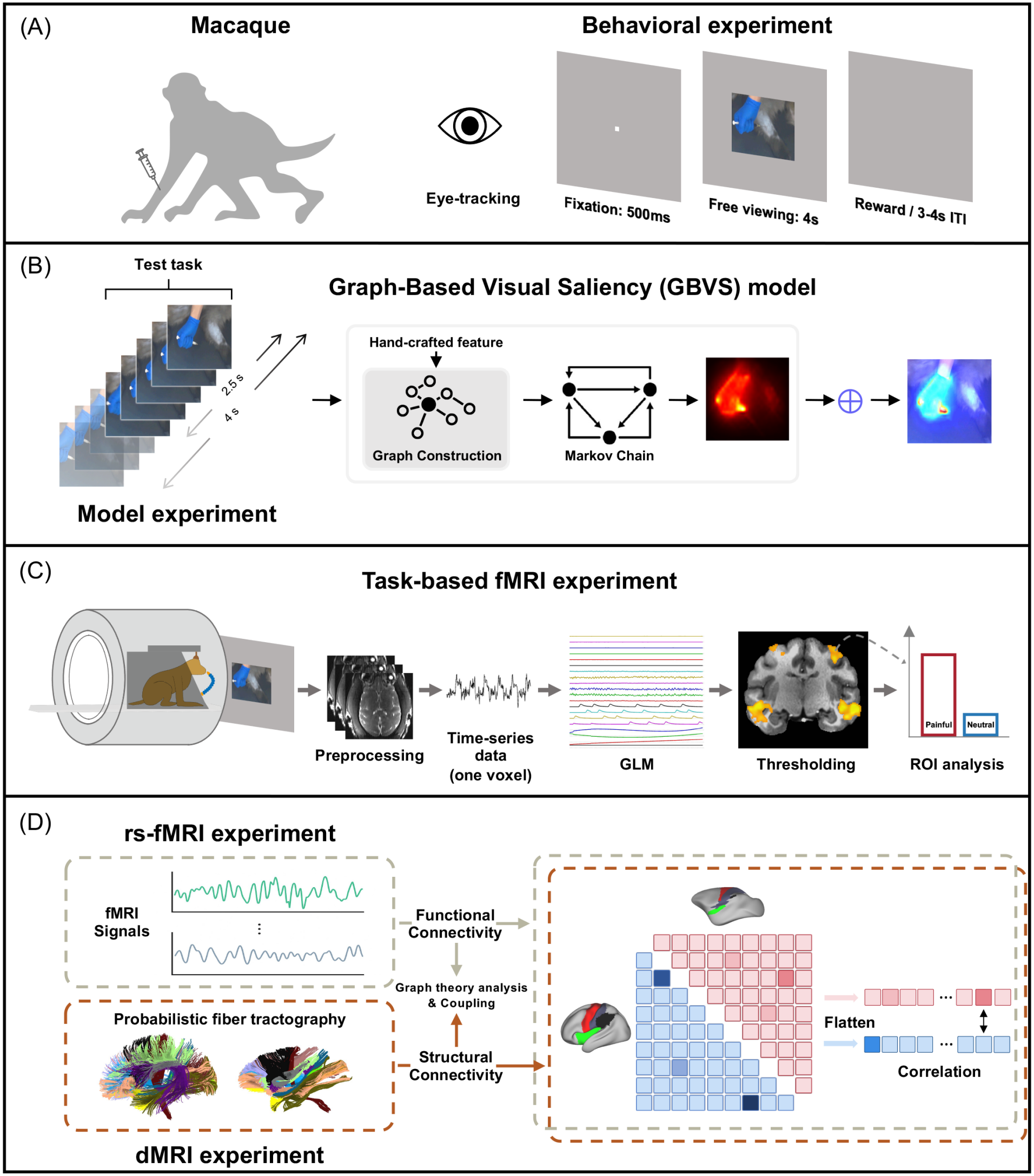
Experimental Paradigm. (A) Behavioral Experiment: Each trial included three phases: fixation, free viewing, and a reward for correct responses or a timeout period following interruption of video viewing, during which eye movements were recorded. (B) Model experiment: Each experimental stimulus was fed to the Graph-Based Visual Saliency (GBVS) model frame by frame to generate a visual saliency map for each video clip. The GBVS model was used to predict bottom-up visual salience via graph-theoretical computations. (C) Task-based functional magnetic resonance imaging (fMRI) Experiment: An event-related design was conducted to capture brain activity in a 3T scanner. Voxel-wise time courses were extracted from the preprocessed 4D images and modeled using a general linear model (GLM) with stimulus timings convolved with a hemodynamic response function (HRF) and nuisance regressors (e.g., head motion and baseline drifts). Finally, voxel-wise signal changes for each condition were extracted and used for subsequent region of interest (ROI) analyses. (D) Resting-state fMRI (rs-fMRI) and diffusion MRI (dMRI) Experiments: For each subject, functional connectivity (FC) was computed from rs-fMRI as Fisher z-transformed Pearson correlations between ROI time series, while structural connectivity (SC) was estimated from dMRI using probabilistic fiber tractography. For cross-species comparison, subject-level matrices were z-score normalized, averaged within species, flattened, and compared using Spearman’s rank correlation. To assess regional network organization, we calculated node strength and weighted nodal efficiency from SC and FC matrices. Structure–function coupling (SFC) was calculated for each node as the Spearman correlation between its SC and FC connection profiles.

## Results

### Macaques Show a Context-Dependent Gaze Bias during Pain Observation

To examine attentional responses to observed conspecific pain while limiting facial social cues [30] and the influence of gaze avoidance [27, 31], we adapted visual observation paradigms developed for humans [22, 32] and chimpanzees [26], using macaque arms and arm-shaped control objects [33]. In a free-viewing experiment conducted outside the scanner, five macaques viewed videos depicting the apparent penetration of a macaque arm or an arm-shaped control object by a syringe (the painful condition), or a syringe penetrating a blank area adjacent to the arm or object (the neutral condition) (Fig. 2A; Movies S1–S4).

**Fig. 2.**
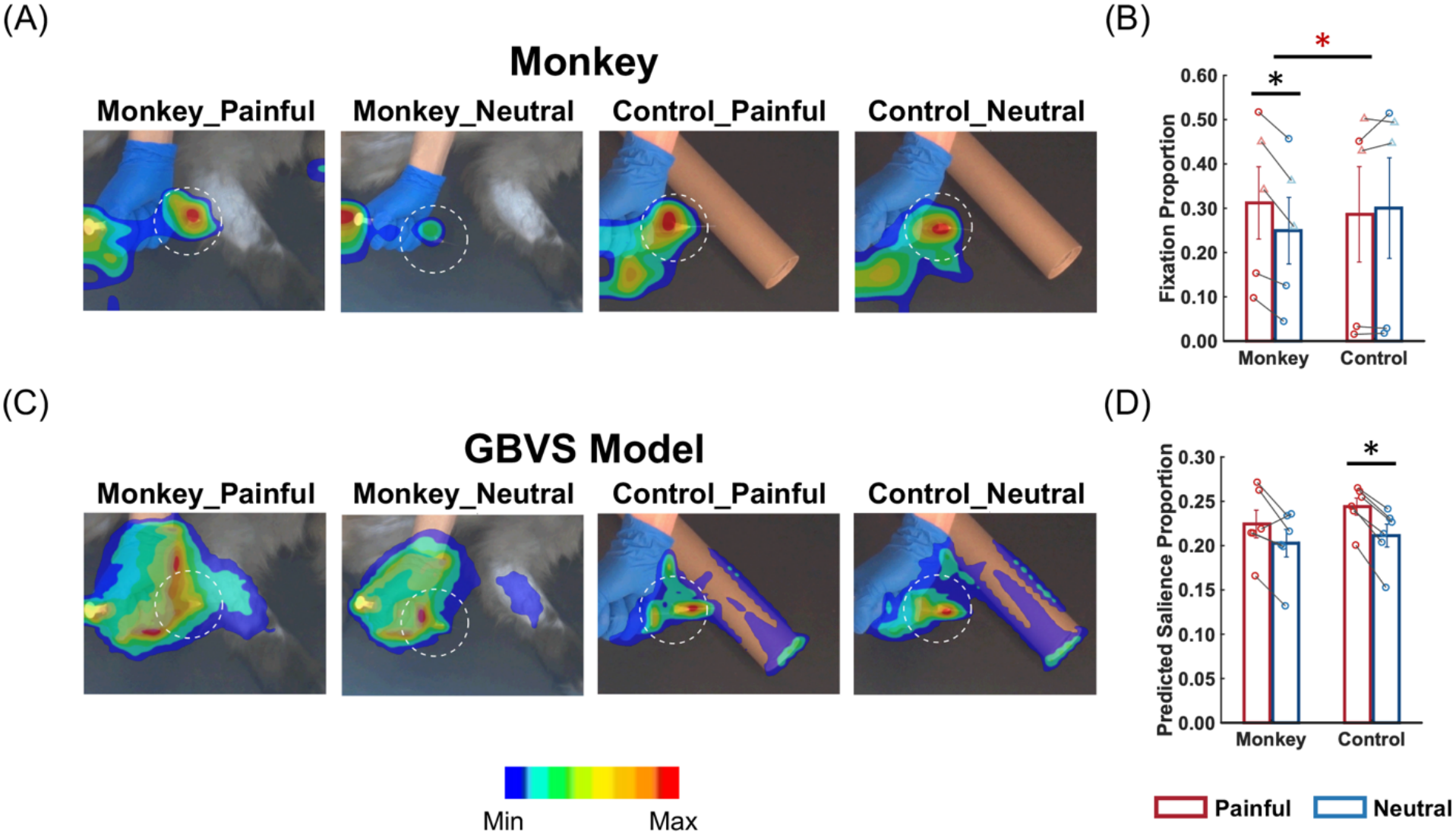
Behavioral Responses to Painful versus Neutral Stimuli. (A) Gaze heatmaps shown for Monkey B as an example, illustrating the spatial distribution of gaze across monkey and control object stimuli under painful and neutral conditions. The heatmaps were generated by aggregating gaze data across multiple trials for each stimulus condition using Gaussian kernel density mapping. (B) Fixation proportions within the area of interest (AOI) surrounding the syringe tip in response to painful and neutral conditions for both monkey and control object stimuli. The fixation proportion for each trial was calculated by dividing the fixation time within the AOI by the total fixation time on the entire stimulus. Error bars represent the standard error of the mean (SEM) across subjects. Dark circular markers denote the three macaques included in the task-based functional magnetic resonance imaging (fMRI) experiment, while light triangular markers represent additional macaques used in the behavioral experiment as well as in resting-state fMRI (rs-fMRI) and diffusion MRI (dMRI) experiments. (C) Salience maps generated by GBVS for monkey and control stimuli under painful and neutral conditions. (D) Proportion of predicted salience within the AOI for painful and neutral conditions, calculated as AOI salience divided by total image salience. Both behavioral and salience analyses focused on the final 2.5 s of each video. Error bars represent SEM across six stimulus types (3 syringe sizes × 2 fluid colors), with individual stimulus types shown as separate circular markers. AOIs are indicated by white dashed circles. Black asterisks indicate a significant difference between painful and neutral conditions, and red asterisks represent a significant interaction effect between Category (monkey and object) and Condition (painful and neutral). *, *p* < 0.05.

Gaze heatmaps revealed more concentrated fixations around the syringe tip during painful than neutral conspecific videos (Fig. 2A, Monkey B; Fig. S1, other subjects). This pattern resembles the attentional bias reported in humans [23, 29, 34] and chimpanzees [26]. We quantified fixation using a nonparametric two-way repeated-measures analysis of variance (ANOVA) with Category (monkey vs. object) and Condition (painful vs. neutral) as within-subject factors. Total fixation time across the entire stimulus did not differ significantly by Category [*F*_(1,4)_ = 4.155, *p* = 0.111], Condition [*F*_(1,4)_ = 0.021, *p* = 0.892], or their interaction [*F*_(1,4)_ = 0.071, *p* = 0.803]. In contrast, the proportion of fixation time within an area of interest (AOI) around the syringe tip showed a significant Category × Condition interaction [Fig. 2B; *F*_(1,4)_ = 10.766, *p* = 0.030], with neither main effect reaching significance [Category: *F*_(1,4)_ = 0.062, *p* = 0.815; Condition: *F*_(1,4)_ = 4.966, *p* = 0.090]. Post-hoc comparisons showed a greater fixation proportion for painful than neutral conspecific stimuli (*p* = 0.043), but not for object stimuli (*p* = 0.500).

To assess whether bottom-up visual salience could account for this category-dependent gaze pattern, we applied the Graph-Based Visual Saliency (GBVS) model [35], which generates saliency maps from low-level image features [36–39]. Using the same AOI definition, we quantified the proportion of predicted salience within the AOI relative to the entire stimulus (Fig. 2C). The model showed main effects of Category [*F*_(1,5)_ = 18.621, *p* = 0.008] and Condition [*F*_(1,5)_ = 17.805, *p* = 0.008], but no significant interaction [*F*_(1,5)_ = 1.092, *p* = 0.344; Fig. 2D]. Post-hoc comparisons showed higher predicted AOI salience in the painful than in the neutral condition for object stimuli (*p* = 0.028), whereas the corresponding comparison was not significant for conspecific stimuli (*p* = 0.116). These findings suggest that the observed conspecific-related gaze bias was not readily explained by bottom-up salience as captured by GBVS.

### Cortical Regions Preferentially Responsive to Observed Conspecific Pain in Macaques

To identify cortical responses preferentially associated with observed conspecific pain, we first contrasted monkey_painful and monkey_neutral stimuli in a whole-brain analysis, following human pain-observation studies [22, 40–43]. This comparison identified 11 regions consistently across the three macaques (Tables S1 and S2). We then examined whether the painful–neutral response difference was greater for conspecifics than for control objects [33, 44], using the Category × Condition interaction within these regions of interest (ROIs) [45, 46].

Nine of the 11 regions showed significant interactions in this direction after false discovery rate (FDR) correction (all *p* < 0.05; Table S3). These included the ACC, insula, primary somatosensory cortex (SI), area 7 in the inferior parietal lobule (IPL), premotor cortex (PM), caudal ventrolateral prefrontal cortex (caudal_vlPFC), lateral belt areas (lat_belt), fundus of the superior temporal sulcus (STSf), and visual area 2 (V2). All nine regions showed stronger responses to painful than neutral conspecific stimuli, whereas a corresponding increase for object stimuli was observed only in V2 (Fig. 3; Fig. S2).

**Fig. 3.**
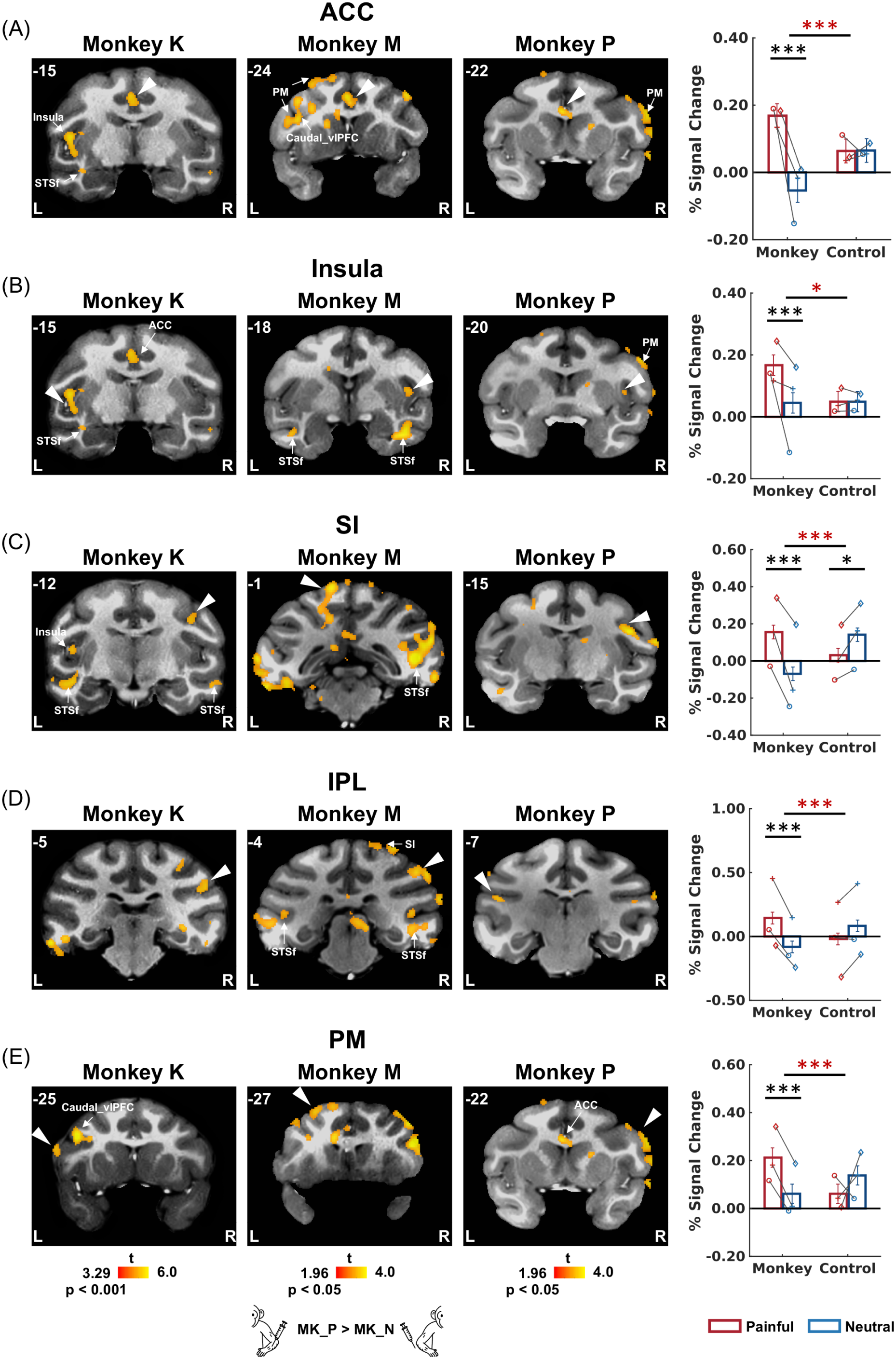
Task-based fMRI Responses to Painful versus Neutral Stimuli in Core Empathy-Related Brain Regions. Task-based functional magnetic resonance imaging (fMRI) responses to monkey_painful (MK_P) versus monkey_neutral (MK_N) stimuli are shown in coronal slices at the peak of core empathy-related ROIs for three monkeys (K, M, P). The anterior–posterior position of each slice is indicated at the top left (mm relative to the interaural canal). ROI names are listed at the top of each row: ACC (A), insula (B), SI (C), IPL (D), and PM (E). ROI locations are highlighted by solid white triangles, while white arrows denote other identified regions. Most clusters appeared bilaterally. Activations appear predominantly unilateral in the figure due to the slice selection. Notably, the insula activations in Monkey M, as well as the insula and SI activations in Monkey P, were confined to the right hemisphere. Adjacent plots show brain responses to painful and neutral conditions for both monkey and control object stimuli (mean ± standard error of the mean (SEM)). Circular, cross, and diamond markers represent monkeys K, M, and P, respectively. Black asterisks indicate a significant difference between painful and neutral conditions, and red asterisks denote a significant interaction between Category (monkey vs. object) and Condition (painful vs. neutral). *, *p* < 0.05; ***, *p* < 0.001, false discovery rate (FDR) corrected. CR_P, control_painful; CR_N, control_neutral. ACC, anterior cingulate cortex; SI, primary somatosensory cortex; IPL, inferior parietal lobule; PM, premotor cortex.

### Cortical Regions Associated with Pain Observation in Humans: A Meta-Analysis

Previous meta-analyses of pain empathy in humans have included both facial and body-related stimuli [5, 47, 48]. However, accumulating evidence suggests that these stimulus categories engage partially distinct neural systems during pain observation [47, 49]. Moreover, studies employing cognitively demanding tasks, such as explicit pain evaluation or self-referential judgments, may preferentially recruit frontal regions. To improve cross-species comparability and minimize such confounds, we conducted a meta-analysis restricted to human studies employing body-related pain-observation paradigms (Fig. 4A). Specifically, we excluded studies involving facial stimuli or primarily requiring explicit pain-intensity judgments or self-referential perspective taking. The systematic search yielded 147 non-duplicate records, of which 22 studies met the inclusion criteria (Fig. S3; Table S4; see SI Appendix, Materials and Methods).

**Fig. 4.**
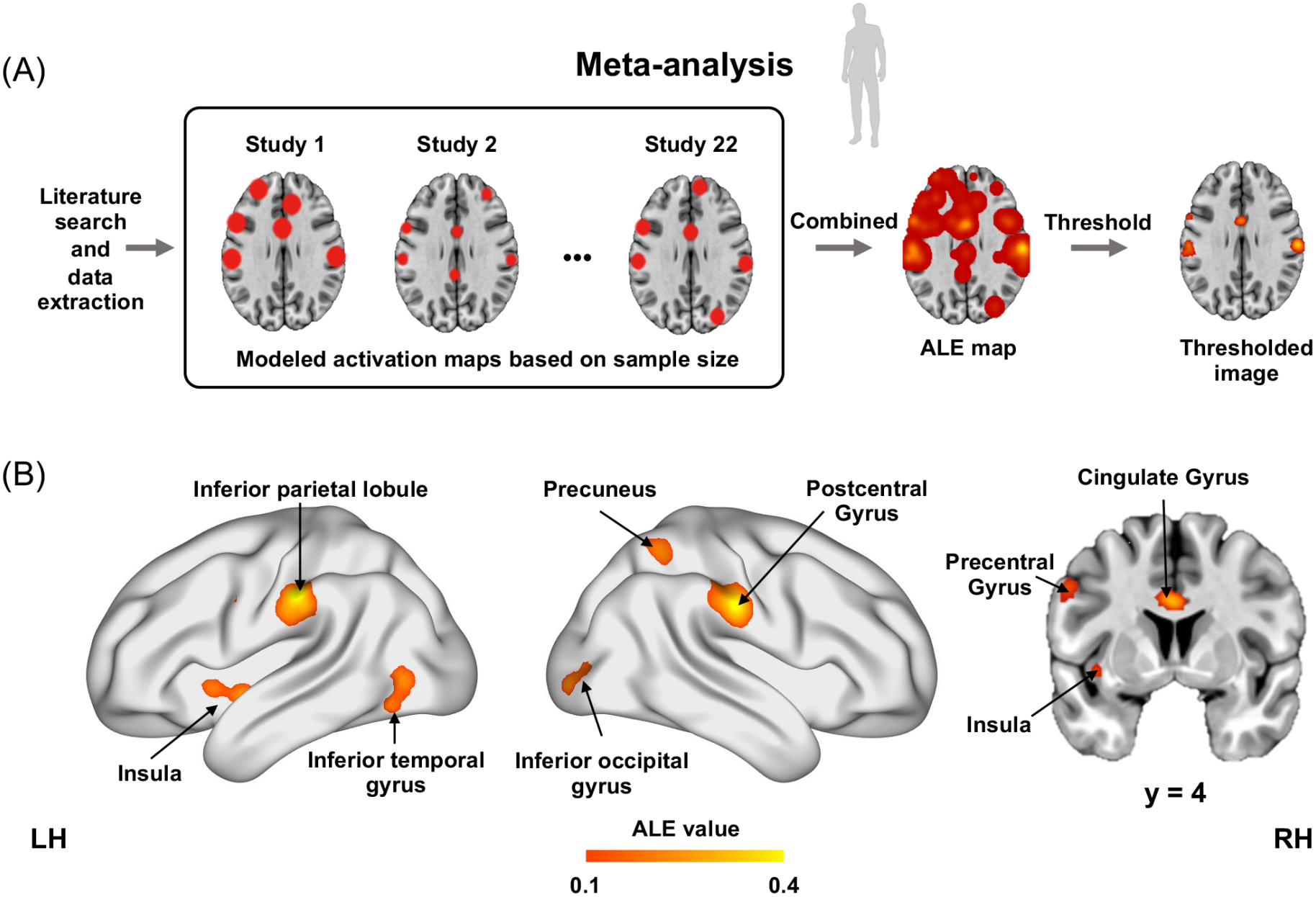
Empathy-Related Brain Regions in Humans Revealed by a Meta-Analysis of Body-Related Pain-Observation Studies. (A) Workflow of meta-analysis. The modeled activation (MA) maps were generated by convolving each group of foci with a Gaussian kernel, with the kernel width determined by the sample size. The activation likelihood estimation (ALE) image was generated by taking the union of all MA maps and then thresholding to yield the final results. (B) Results from the ALE meta-analysis of pain empathy-related studies in humans. The locations of brain regions are shown in lateral views and in a coronal view of the human brain. Clusters are identified using a voxel-level cluster-forming threshold of p < 0.001 and a cluster-level family-wise error (FWE)-corrected threshold of *p* < 0.05. Arrows point to the center of each cluster, with the corresponding Talairach Daemon anatomical label provided.

The meta-analysis revealed convergent activation in the left insula (Brodmann area 13; BA13), left cingulate gyrus (BA24), right postcentral gyrus (BA2), left IPL (BA40), and left precentral gyrus (BA6), as well as the right precuneus (BA7) and regions in the occipital and temporal lobes (Fig. 4B; Table S5). Notably, this pattern of cortical recruitment broadly resembled that observed in macaques, including the insula, ACC, SI, IPL, and PM.

### Cross-Species Similarity in Functional and Structural Connectivity among Pain-Observation Regions

To assess whether this regional correspondence extended to network connectivity, we compared functional connectivity (FC) and structural connectivity (SC) among five corresponding regions in humans and macaques: the insula, ACC, SI, IPL, and PM. Primary analyses focused on nine macaques from the Institute of Biophysics (IBP) with both FC and SC data, increasing sample size while maintaining a consistent cohort across analyses. For humans, both FC and SC data were obtained from the same 68 participants in the Human Connectome Project (HCP). Bilateral group-level ROIs were defined from conjunction maps of the three task-fMRI macaques and from the human meta-analysis to ensure consistent regional definitions across individuals within each species (Fig. 5A–B). Spearman’s rank correlations revealed positive cross-species associations for both FC (r = 0.381, *p* = 0.010; Fig. 5G) and SC (r = 0.700, *p* < 0.001; Fig. 5H).

**Fig. 5.**
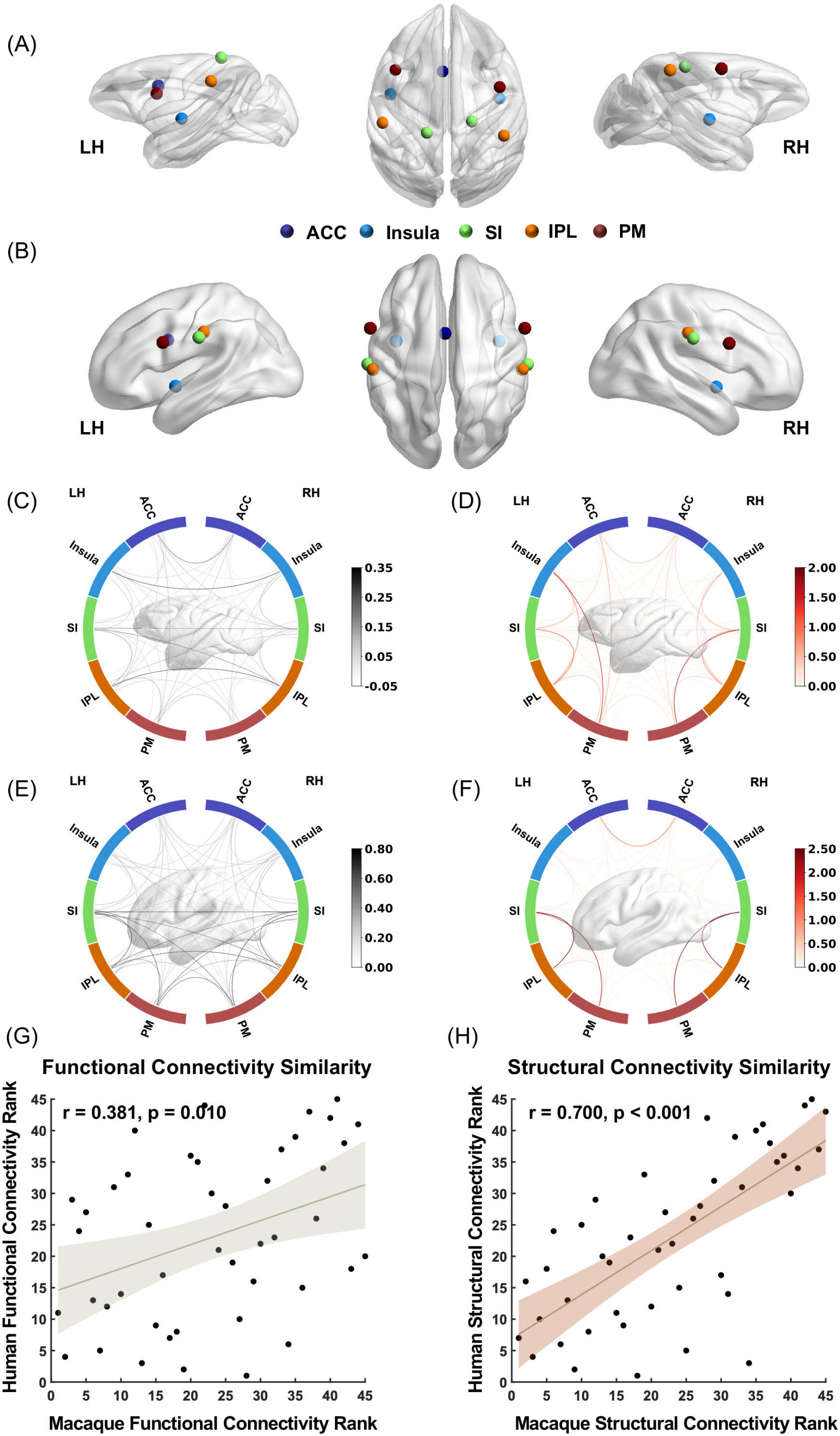
Cross-Species Comparison of Functional and Structural Connectivity within Core Empathy-Related Regions. (A) Locations of group-level core empathy-related regions of interest (ROIs) in macaques from the task-based fMRI experiment. (B) Locations of core empathy-related ROIs in humans from meta-analysis. ROIs are shown on the lateral and dorsal views of the respective template inflated surfaces. Spheres of different colors represent distinct brain regions. (C–F) Circular plots illustrating connectivity within the empathy network: functional (C) and structural (D) connectivity in macaques (n = 9), and functional (E) and structural (F) connectivity in humans (n = 68). The color intensity of the connections indicates connection strength, with FC weights expressed as Fisher z-transformed Pearson correlation coefficients. (G–H) Spearman’s correlation between humans and macaques for functional connectivity (derived from resting-state functional magnetic resonance imaging (rs-fMRI)) (G) and for structural connectivity (derived from diffusion magnetic resonance imaging (dMRI) tractography) (H). Each point in the scatterplots represents the rank of the connection between one pair of brain regions. The solid line indicates the line of best fit, and the shaded area represents the 95% confidence interval.

These findings were consistent across individual-specific and group-level ROI definitions in the three task-fMRI macaques (Figs. S4 and S5). Similar cross-species SC patterns were also observed in the independent Kunming Institute of Zoology (KIZ) cohort and the combined dataset (Fig. S6).

### Different Regional Network Properties in Humans and Macaques

We next examined whether corresponding regions differed in their relative prominence within structural and functional networks in humans and macaques. We quantified node strength, defined as the sum of a node’s connection weights (Fig. 6A–D), and examined nodal efficiency as a complementary measure of path-based network integration (Fig. S7), with both measures yielding broadly consistent patterns. Supplementary analyses in the three task-fMRI macaques and the expanded structural cohort (n = 31) yielded broadly consistent results for node strength (Fig. S8A–C) and nodal efficiency (Fig. S9). All pairwise regional comparisons were FDR corrected.

**Fig. 6.**
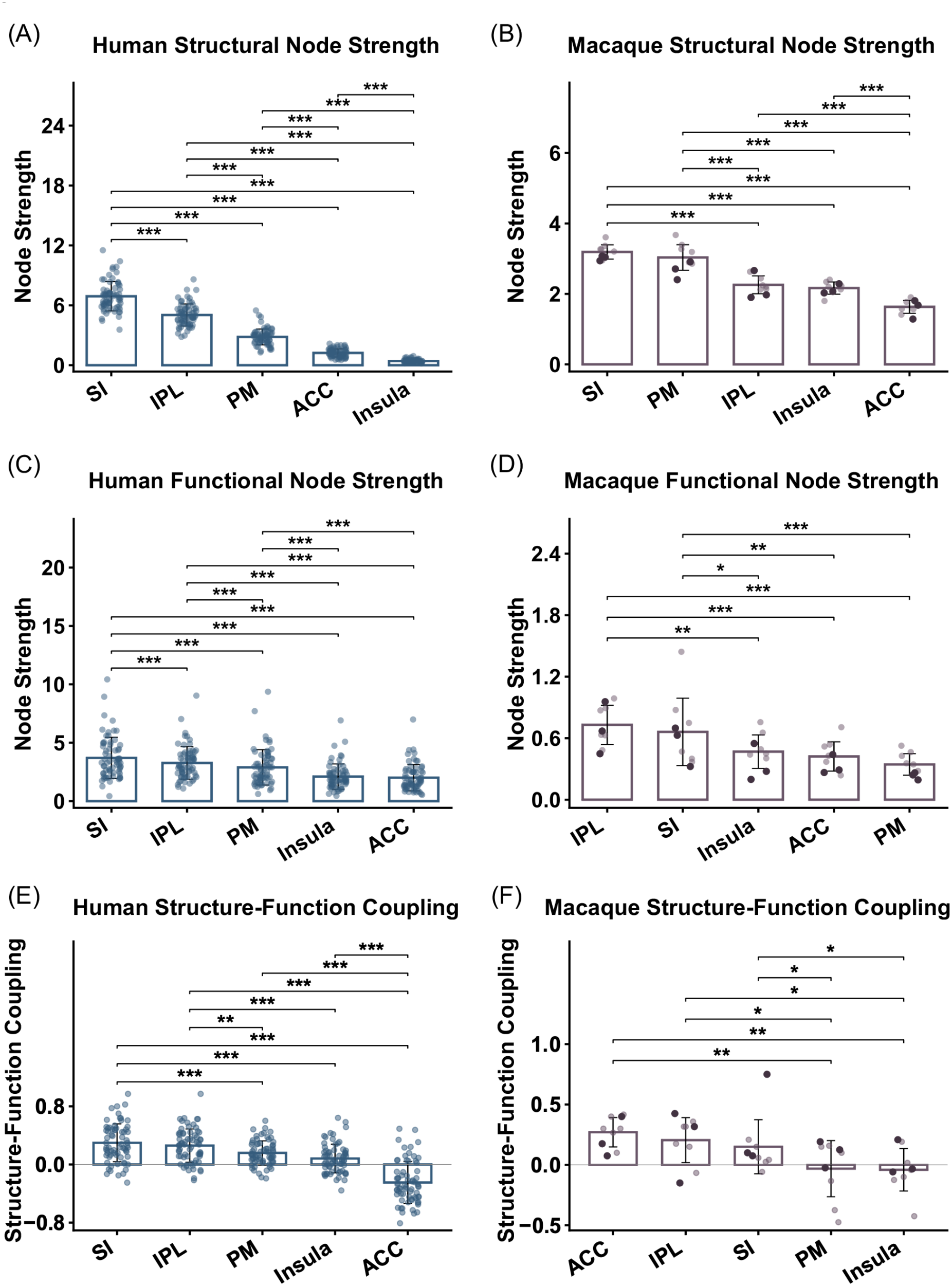
Regional network properties in humans and macaques. Structural node strength in (A) humans (n = 68) and (B) macaques (n = 9); functional node strength in (C) humans (n = 68) and (D) macaques (n = 9); and regional structure–function coupling (SFC) in (E) humans (n = 68) and (F) macaques (n = 9). Node strength is expressed as the sum of retained connection weights (Fisher z-transformed correlation coefficients for FC), and SFC as the untransformed Spearman correlation coefficient. Points represent participant-level bilateral means; bars and error bars indicate mean ± standard deviation (SD). In the macaque panels, darker points indicate the three task-fMRI macaques. Statistics were performed on hemisphere-level observations using mixed-effects models. Brackets indicate significant pairwise region-of-interest (ROI) comparisons after Benjamini–Hochberg false discovery rate (FDR) correction; nonsignificant comparisons are omitted. *, *p* < 0.05; **, *p* < 0.01; ***, *p* < 0.001. ACC, anterior cingulate cortex; SI, primary somatosensory cortex; IPL, inferior parietal lobule; PM, premotor cortex.

In humans, structural node strength was highest in SI, followed by IPL, PM, ACC, and insula (all pairwise *p* < 0.001; Fig. 6A). In macaques, SI and PM showed higher structural node strength than the remaining regions (all *p* < 0.001), whereas the insula exceeded the ACC (p < 0.001; Fig. 6B). Notably, both ACC–insula and IPL–PM showed opposite relative orderings across species.

Functional node strength largely followed the structural profile in humans, although the ACC–insula difference was not significant (all other pairwise p < 0.001; Fig. 6C). In macaques, IPL and SI showed higher functional node strength than the insula, ACC, and PM (all p < 0.05; Fig. 6D). In contrast to their opposite structural orderings, IPL showed higher functional node strength than PM in both species.

Given these differences in regional node strength profiles between SC and FC, we further examined the extent to which regional functional connectivity follows underlying anatomical connectivity across species by quantifying structure–function coupling (SFC) as the Spearman correlation between each region’s SC and FC profiles. In humans, SFC was lower in the ACC than in all other regions (all *p* < 0.001; Fig. 6E). In macaques, the ACC showed higher SFC than the insula and PM (both *p* = 0.006; Fig. 6F), opposite to their orderings in humans. The mean SFC values in the three task-fMRI macaques (n = 3) showed similar ACC–insula and ACC–PM orderings (Fig. S8D).

Together, these findings reveal species-related differences in regional network properties, particularly in structural connectivity. Both ACC–insula and IPL–PM showed reversed orderings of structural network prominence across species, with the ACC–insula relationship also reversed in SFC.

## Discussion

In this study, we characterized macaques’ behavioral and neural responses to observed conspecific pain and compared the associated cortical organization with that implicated in human pain empathy. Macaques preferentially attended to pain-related regions when observing conspecific painful events, a pattern not reproduced by a model of bottom-up visual salience. Awake task-based fMRI identified distributed cortical regions preferentially responsive to conspecific pain-related events, including five core regions—ACC, insula, SI, IPL, and PM—that broadly corresponded to those identified in our meta-analysis of human pain-observation studies. Functional and structural connectivity among these regions showed broadly similar patterns across species. Despite these similarities, the relative structural network prominence of the ACC–insula and IPL–PM pairs was reversed across species, as was the ACC–insula ordering in SFC. These findings suggest evolutionary continuity in the cortical and connectional framework supporting responses to others’ pain, alongside selective differentiation in regional network roles.

### A Controlled Paradigm for Investigating Empathy-Related Responses in Macaques

In the present study, we developed a controlled experimental paradigm to investigate pain empathy in macaques using arm stimuli, thereby avoiding potential confounds associated with conventional face-based stimuli [30]. Although the stimuli lacked overt injury cues, such as bleeding, the depicted injection procedures closely resembled the animals’ routine laboratory experiences. Their prior experience with injections, either directly or through observing conspecifics, may have helped them recognize these events as potentially painful. Using this paradigm, we found that macaques showed a greater proportion of fixation time within pain-related regions when viewing painful compared with neutral conspecific stimuli, whereas no corresponding difference was observed for inanimate control stimuli. This attentional bias is consistent with previous observations in chimpanzees [26] and humans [29, 34], suggesting similar pain-related attentional responses across primates.

To assess whether visual salience could account for the observed attentional bias, we applied GBVS, a well-established model of bottom-up visual salience [35]. Although the model detected differences in salience across stimulus conditions, it did not reproduce the category-specific gaze pattern observed in macaques. In particular, GBVS predicted higher AOI salience in the painful than in the neutral condition for object stimuli, whereas macaques showed a gaze bias specifically in the conspecific context. These findings suggest that the observed attentional bias reflected in macaques’ gaze behavior cannot be readily explained by bottom-up visual salience alone. Moreover, although sharp needles may evoke aversive responses [50, 51], the absence of a corresponding gaze bias for inanimate controls, together with comparable total fixation times and task completion rates across conditions, argues against generalized fear of the syringe as the primary explanation.

These findings provide behavioral evidence for empathy-related responses to conspecific pain in macaques and establish a controlled paradigm for investigating their neural substrates.

### Distributed Pain Empathy-Related Cortical Regions Across Primates

Using awake task-based fMRI, we identified a distributed set of cortical regions responding more strongly to painful than neutral events involving conspecifics, with smaller or absent differences for the corresponding object events. These regions showed substantial correspondence with those identified in our meta-analysis of human body-related pain-observation studies, including five core regions—the ACC, insula, SI, IPL, and PM—widely implicated in human empathy for pain [3, 5, 47].

Among these regions, the ACC and insula are particularly notable given their established involvement in pain empathy in humans [3, 5, 47] and evidence for related processes in rodents [20, 52–54]. In humans, both regions are recruited during direct pain experience and the observation of others’ pain, implicating them in the affective processing of pain and vicarious responses [3, 55]. Although direct pain experience was not examined in our macaque experiments, a previous study reported cingulate and insular activation during pressure stimulation in a macaque model of postoperative pain [56]. In the present study, ACC activation was primarily localized to area 24 and adjacent gyral regions (Fig. S10A–C), which have been strongly implicated in social and affective processing [15, 20, 57, 58]. Insular activation was predominantly localized to the anterior/dysgranular portion (Fig. S10D), consistent with findings from human pain-empathy studies [3, 5, 47]. These observations support an evolutionarily conserved involvement of the ACC and insula in processing others’ pain.

Beyond the ACC and insula, we identified SI, IPL, and PM, regions also implicated in human pain empathy [3, 5, 47]. In humans, SI contributes to the sensory-discriminative processing of pain, including its intensity, location, and quality [59, 60], while SI and IPL are recruited during the observation of acute pain inflicted on body parts [47]. Premotor regions are also engaged during the observation of pain involving body parts, particularly the hands [3, 61, 62]. Together, these regions may contribute to representing others’ bodily states [63] and anticipating the consequences of observed painful events [47, 64]. The recruitment of SI, IPL, and PM in macaques thus parallels human findings, extending the cross-species correspondence beyond the ACC and insula to a broader set of somatosensory and frontoparietal regions.

In addition to these core regions, both macaques and humans exhibited responses in occipital and temporal visual regions, potentially reflecting enhanced processing of socially relevant visual information [65, 66]. The human meta-analysis also identified the precuneus, implicated in self-referential processing and perspective-taking [67], whereas macaque task-fMRI identified caudal_vlPFC and auditory-related lat_belt, potentially associated with social processing [18, 68, 69] and cross-modal influences [70], respectively. Further studies are needed to clarify the specific roles of these additional regions in pain empathy across primates.

### Cross-Species Similarity in Connectivity Patterns but Differences in Regional Network Properties

To further examine the evolutionary continuity of the neural substrates of pain empathy, we compared functional and structural connectivity among corresponding cortical regions in humans and macaques. Structural connectivity provides the anatomical substrate for interregional communication, whereas functional connectivity reflects coordinated neural activity [71, 72]. Their organization is fundamental to information integration across cortical systems [73], including the acquisition of empathic responses [7]. Functional responses and connectivity profiles therefore provide complementary evidence for assessing neural correspondence across species [74, 75]. Our analyses revealed cross-species similarities in both functional and structural connectivity, with broadly consistent patterns across macaque samples. In conjunction with the task-fMRI findings, these patterns support evolutionary continuity in the connectional framework linking regions implicated in the affective and sensorimotor processing of others’ pain [3, 4].

Importantly, the overall connectivity similarity was accompanied by species-related differences in the relative network properties of the ACC and insula. In humans, the ACC showed higher structural node strength and nodal efficiency than the insula, whereas both orderings were reversed in macaques. A comparative study of the self-processing network similarly reported a shift in structural hub prominence from insular regions in macaques toward cingulate regions in humans [76]. This parallel is particularly relevant to empathy, which involves relating others’ affective states to one’s own while maintaining self–other distinction [77]. Our SFC analyses further revealed that the ACC showed lower SFC than the insula in humans but higher SFC in macaques. Thus, in both species, the structurally more prominent of these two regions showed lower correspondence between its structural and functional connectivity profiles. Such variation in SFC may reflect regional differences in the extent to which functional connectivity is constrained by underlying anatomical connectivity [78, 79]. The insula contributes to interoceptive and affective processing, whereas the ACC participates in evaluating others’ outcomes and guiding social behavior [15, 17, 80]. Differences in the relative network roles of these two regions may therefore influence how self-related affective information is integrated with social evaluation during empathy.

IPL and PM also showed different relative network properties across species. Both node strength and nodal efficiency revealed opposite structural IPL–PM orderings between humans and macaques, whereas IPL was more prominent than PM in functional connectivity in both species. Premotor and inferior parietal regions contribute to representing observed actions and anticipating their consequences, and are recruited during the observation of painful bodily events in humans [3]. Comparative studies have identified differences in frontoparietal action-observation pathways across primates, with potential implications for imitation and observational learning [81]. Our findings extend this perspective to neural systems implicated in pain empathy, suggesting that information about observed actions and their consequences may be integrated differently with affective and social information across species.

## Conclusions

In summary, by establishing a controlled experimental paradigm for investigating pain empathy in macaques, our study provides a comparative basis for understanding the evolution of its neural substrates. Our findings reveal a broadly conserved cortical and connectional framework for processing others’ pain across primates, within which regional network roles exhibit selective differentiation, particularly in structural connectivity. The evolution of empathy may thus involve both the preservation of a common neural foundation for processing others’ pain and changes in how affective and action-related information is integrated with self-related processing and social evaluation.

## Materials and Methods

Five male rhesus macaques (Macaca mulatta) viewed videos depicting a syringe apparently penetrating a conspecific’s arm or an arm-shaped control object, or entering an adjacent blank area (2 categories × 2 conditions). Eye tracking quantified fixation within a predefined syringe-tip area of interest, and the GBVS model was used to assess bottom-up visual influences. Three macaques also underwent awake, monocrystalline iron oxide nanocolloid (MION)-enhanced task-based fMRI. Cortical regions were identified from the conspecific painful-versus-neutral comparison, and Category × Condition interactions were assessed using leave-one-run-out ROI estimates. Corresponding regions in humans were identified through an activation likelihood estimation (ALE) meta-analysis of 22 studies involving observed body-related pain. Cross-species connectivity analyses focused on five bilateral regions: ACC, insula, SI, IPL, and PM. The primary macaque cohort comprised nine animals with both resting-state fMRI (rs-fMRI) and diffusion magnetic resonance imaging (dMRI) data, while additional macaques were included in supplementary structural connectivity analyses (31 macaques in total). All human connectivity analyses used the same 68 participants from the HCP. Similarity between species-level connectivity matrices was quantified with Spearman rank correlations. Graph-theoretical analyses characterized regional node strength, with nodal efficiency examined as a complementary measure. Regional SFC was quantified as the Spearman correlation between each region’s structural and functional connectivity profiles. Regional comparisons were performed using mixed-effects models with FDR correction. All macaque procedures were approved by the Institutional Animal Care and Use Committee of the Institute of Biophysics, Chinese Academy of Sciences (IBP-NHP-003). Human data were obtained from the HCP under its approved protocols. Detailed procedures are provided in SI Appendix, Materials and Methods.

## Supporting information

Movie S1. Macaque stimulus in the painful condition

Movie S2. Macaque stimulus in the neutral condition

Movie S3. Control object stimulus in the painful condition

Movie S4. Control object stimulus in the neutral condition

## Acknowledgments

We thank the staff members of the National Research Facility for Phenotypic & Genetic Analysis of Model Animals (Primate Facility) (https://cstr.cn/31137.02.NPRC), for providing technical support and assistance in data collection. We thank Tianshu Yang and Zhaojin Cheng for the animal surgery.

## Data, Materials, and Software Availability

Human resting-state fMRI and diffusion MRI data are available through the Human Connectome Project (HCP) Young Adult dataset (https://www.humanconnectome.org/study/hcp-young-adult). Source data underlying all figures and tables in the main text and SI Appendix, together with custom analysis scripts necessary to reproduce the reported results, will be made publicly available on Zenodo (https://doi.org/10.5281/zenodo.24800289) upon publication. The raw macaque neuroimaging datasets are currently being used in other ongoing studies and are available from the corresponding author upon reasonable request. The studies included in the meta-analysis are listed in Table S4. Representative experimental stimuli are provided in Movies S1–S4.

## Author Contributions

**Conceptualization:** Minghui Zhao, Chencan Ma, Lunhao Yu, Ning Liu

**Data Curation:** Minghui Zhao, Chencan Ma, Lunhao Yu, Ning Liu

**Formal Analysis:** Minghui Zhao, Chencan Ma, Zichen Wang, Ning Liu

**Funding Acquisition:** Ning Liu

**Investigation:** Minghui Zhao, Chencan Ma, Lunhao Yu, Zichen Wang, Haoyun Deng, Yumeng Xin, Jianxiong Ruan, Zhentao Zuo, Ning Liu

**Methodology:** Minghui Zhao, Chencan Ma, Zichen Wang, Lunhao Yu, Jianxiong Ruan, Zhentao Zuo, Ning Liu

**Project Administration:** Ning Liu

**Resources:** Jianhong Wang, Zhentao Zuo, Ning Liu

**Software:** Minghui Zhao, Chencan Ma, Zichen Wang, Ning Liu

**Supervision:** Ning Liu

**Validation:** Minghui Zhao, Chencan Ma, Zichen Wang, Ning Liu

**Visualization:** Minghui Zhao, Chencan Ma, Zichen Wang, Ning Liu

**Writing – Original Draft Preparation:** Minghui Zhao, Chencan Ma, Zichen Wang, Ning Liu

**Writing – Review & Editing:** Minghui Zhao, Chencan Ma, Zichen Wang, Lunhao Yu, Haoyun Deng, Yumeng Xin, Jianxiong Ruan, Jianhong Wang, Zhentao Zuo, Ning Liu

