## Supplementary Materials for "Conserved Neural Substrates of Pain Empathy with Species-Dependent Network Architecture in Humans and Macaques"

#### Materials and Methods

##### Participants

In accordance with ethical considerations (e.g., 3Rs requirements), the sample size for each experiment was determined based on prior non-human primate (NHP) literature [1-6]. Five male rhesus monkeys (Monkey K, M, P, B, N; *Macaca mulatta*, 9-11 years old, 8-11 kg) were used in the behavior experiment, and three of them (Monkey K, M, P) participated in the task-based functional magnetic resonance imaging (fMRI) experiment. Behavioral testing preceded the fMRI experiments by several weeks. All five monkeys underwent resting-state fMRI (rs-fMRI) scans. Additionally, four more male rhesus monkeys (8-10 years old, 8-12 kg) were included in the rs-fMRI experiment. They were acquired from the same primate breeding facility, where they had social group histories as well as group-housing experiences until their transfer to the Institute of Biophysics (IBP), Chinese Academy of Sciences (CAS), at the age of approximately 4 years. All nine IBP macaques had been housed at the IBP for 4-6 years before this experiment. Each monkey was surgically implanted with a magnetic resonance (MR)-compatible head post under sterile conditions, using isoflurane anesthesia. After recovery, subjects were trained to sit in a plastic restraint chair and fixate on a central target for long durations with their heads fixed, facing a screen on which visual stimuli were presented [7, 8].

For the diffusion magnetic resonance imaging (dMRI) experiments, we included a total of 31 rhesus macaques (*Macaca mulatta*, 14 males, aged 6-15 years). Of these, nine monkeys (previously described) were scanned locally at the IBP, while the remaining 22 were scanned at the Kunming Institute of Zoology (KIZ), CAS (5 males, aged 6-15 years). The monkeys from KIZ were from the same breeding facility and housed in social groups.

All experimental procedures complied with the US National Institutes of Health Guide for the Care and Use of Laboratory Animals and were approved by the Institutional Animal Care and Use Committee (IACUC) of IBP (IBP-NHP-003).

For functional and structural connectivity analyses in humans, we randomly selected 68 healthy participants (28 males, aged 25–33 years) with both rs-fMRI and dMRI data from the Young Adult cohort of the Human Connectome Project (HCP) (www.humanconnectome.org). Data collection protocols were approved by the institutional review boards (IRBs) of a consortium of institutions in the United States and Europe, led by Washington University (St. Louis) and the University of Minnesota (WU-Minn HCP Consortium).

#### Stimuli

We used dynamic video clips to present pain-related events with naturalistic temporal information [9]. Because of the inherent dynamics of videos, which can influence viewers’ looking behaviors, and the difficulty in ensuring that two clips progress simultaneously (e.g., the syringe reaching a specific location at the same time), previous studies have rarely presented two video stimuli side by side, as is done with static images. Therefore, in the present study, each video was shown separately. The videos depicted a syringe apparently penetrating a macaque arm or an arm-shaped control object (painful condition), or penetrating a blank area adjacent to the arm or object (neutral condition). This approach minimizes the influence of several confounding factors: attributes of the observed individual (e.g., pain-related expressions, dominance, familiarity, and gender) as well as the observer’s own behavior (e.g., eye avoidance). These factors are known to shape viewing patterns in monkeys and thus can complicate the interpretation of behavioral measures [10, 11]. Previous human studies have often employed needle penetrations on the face or hands as experimental stimuli, with the efficacy of this paradigm validated through assessments of both behavioral and neural responses [12-14]. The arm shown in the video belonged to a relatively unfamiliar macaque housed in a distant cage within the same room, with limited opportunities for visual and social contact with the viewing macaque. This selection minimized potential effects of social familiarity on viewing behavior. Two monkeys (M and N) served as models for the experiment. Monkey M was used as the model for Monkeys K, P, B, and N, while Monkey N was used for Monkey M. The videos were recorded while the two stimulus macaques were anesthetized, and blunt needles were used to avoid inducing pain. The depicted injections were therefore not accompanied by overt pain-related reactions or visible bleeding. The pain-related stimuli in this study closely resemble the subjects’ routine laboratory experiences, as they typically undergo or observe health-related or experimental injections [e.g., monocrystalline iron oxide nanocolloid (MION) administration] approximately once per week during fMRI experimental periods. Importantly, both the subjects themselves and the conspecifics they observed were awake during these procedures, allowing the animals to directly experience injection-related pain and also to witness others’ behavioral reactions. These experiences may have enabled the macaques to recognize the painful significance of the stimuli.

To minimize habituation effects, we used three syringes of varying sizes, each filled with either black or white fluid [14]. Each participant viewed 24 video clips [2 categories (monkey/control) × 2 conditions (painful/neutral) × 3 syringe sizes × 2 fluid colors (black/white)]. Each video lasted for 4 seconds and subtended a visual angle of $15° \times 12.5°$ when viewed from a distance of 68 cm. The video began with a static image of the arm or object and a gloved human hand holding the syringe. After 1 second, the hand moved the syringe toward the target (arm, object, or blank area). At 1.5 seconds, the syringe contacted the target and remained until the video ended, as shown in Fig. 2A. Low-level image properties, such as mean luminance and contrast, were matched across 24 video clips frame by frame using the SHINE_color toolbox [15].

#### Behavior Experiment Procedure

Behavior experiments were conducted using MATLAB 2016a (MathWorks, Natick, MA) and the MonkeyLogic toolbox [16]. The video stimuli were displayed on a monitor with a resolution of 1920 × 1080 at 60 Hz. The monkeys viewed the monitor from a distance of 68 cm.

All subjects were trained to perform a free-viewing visual task. Their eye positions were monitored using an infrared pupil tracking system (ISCAN, Inc., Woburn, MA, USA) with a sampling rate of 240 Hz. Each trial consisted of three phases: fixation, free viewing, and a reward for correct responses or a timeout period following errors [1, 17] (Fig. 1A). Firstly, the animals were required to fixate on a white square. Once they maintained fixation for 500 ms, the fixation spot disappeared, and the video stimuli appeared on the screen. During this free viewing phase, subjects were allowed to watch the video freely but were required to keep their gaze within the video’s boundaries plus an additional 2.5°. After the video ended, the subjects received a juice reward, followed by a 3000-4000 ms intertrial interval. If the subject’s gaze shifted outside the video during the free viewing phase, the video ended immediately and was not played again, and an additional 1s penalty was added to the intertrial interval. The experiment began with a training phase, during which the subjects were trained to perform the task using a set of cartoon videos not used in the formal experiments. In each session, all movie clips were presented nine times, resulting in a total of 216 (24 × 9) trials per session. The experiments were conducted for four to ten days. Behavioral data were collected mainly on workdays and thus were not continuous, with one- or two-day intervals between recording days. One or two sessions were conducted for each subject each day, depending on the monkey’s performance and motivation (Monkey K: 7 sessions; Monkey M: 10 sessions; Monkey P: 5 sessions; Monkey B: 8 sessions; Monkey N: 7 sessions). Before each session, all subjects completed a 9-point eye position calibration task.

#### Behavior Data Analysis

An in-house MATLAB script was used to preprocess the eye-tracking data. Eye velocity for each location was calculated as the angular distance traversed by the eye within a 4-ms moving window. For each trial, data points with velocities exceeding the threshold of 30°/s were identified as saccades [18]. These data points, along with those within 40 ms before and after them, were excluded, and then linear interpolation was performed [19]. For each completed trial, we measured the fixations lasting 50 ms or more using the EyeMMV toolbox [20]. The total fixation time was calculated as the sum of the fixation durations. For each stimulus, an area of interest (AOI) was defined as a circular area with a 2° visual angle radius centered at the junction of the needle tip and needle tube. Subsequently, we calculated the proportion of fixation time within the AOI in each trial by dividing the fixation time within the AOI by the total fixation time, and averaged these values across completed trials within each stimulus type (i.e., monkey_painful, monkey_neutral, control_painful, control_neutral). Thus, the resulting fixation proportions reflect gaze allocation toward pain-related regions. Note that only fixations occurring after 1.5 s from stimulus onset were included in the analysis of fixation time within the AOI as well as total fixation time, as the needle did not contact the target location until this point. Notably, trial completion rates did not differ across the four stimulus types.

Behavioral data were collapsed across Color, Size, and Day to focus on the effects of Category (monkey vs. object) and Condition (painful vs. neutral), as no significant interactions between Category and/or Condition with any of these factors were observed. Nonparametric repeated-measures two-way ANOVAs were conducted using the Aligned Rank Transform (ART) procedure [21] in R (version 4.4.2; R Core Team, 2024), with Category and Condition as within-subject factors. Animals’ total fixation time and fixation proportion were analyzed at the subject level (n = 5). Post-hoc pairwise comparisons were performed using Wilcoxon signed-rank tests [22, 23].

#### Graph-Based Visual Saliency (GBVS) Model Analysis

To investigate whether the observed gaze bias towards pain-related regions could be attributed to the visual salience, we quantified the visual salience in our stimuli using the bottom-up GBVS algorithm [24]. Based on the tuning properties of primary visual cortex neurons responsive to natural scenes, the GBVS model applies graph-theoretical and Markov chain computations to derive quantitative estimates of visual salience and predict bottom-up attentional allocation [25-28].

Each video was processed frame by frame using GBVS. Analyses were restricted to the final 2.5 s, matching the interval from syringe contact to video offset used in the behavioral analysis. The salience map for each stimulus was normalized by its summed pixel values, and the proportion of salience within the same syringe-tip AOI was calculated. A nonparametric two-way repeated-measures ANOVA assessed Category and Condition, using the six syringe-size/fluid-color combinations (3 sizes × 2 colors) as repeated units. Post-hoc comparisons used Wilcoxon signed-rank tests [22, 23].

#### Task-Based fMRI Experiment Procedure

Task-based fMRI experiments were conducted using Presentation software (Neurobehavioral Systems Inc., Albany, CA, USA). Stimuli were projected onto a translucent screen with an MRI-compatible projector at a resolution of 1024 × 768 at a refresh rate of 60 Hz. The viewing distance for monkeys was 68 cm.

We presented 24 videos to each monkey in a rapid event-related task-based fMRI design. To maximize task-based fMRI scanning efficiency, the first 3 s of each video clip were presented on a constantly visible uniform gray background, followed by a blank interval of 9 s, 11 s, or 13 s. Each stimulus was presented once per run, with each run lasting 5 min and 46 s. Videos were presented in a random order, with a unique randomized sequence for each run. Throughout the experiments, a white fixation cross (0.3°) was displayed at the center of the screen. Monkeys were required to maintain their gaze within 2.5° of the central fixation cross to receive a liquid reward. Eye position was monitored with an infrared pupil tracking system (ISCAN, Inc.). In the reward schedule, the reward frequency increased with fixation duration [7, 8]. Three to four sessions were collected for each animal, with at least a one-week interval between sessions. Only data in which fixation was maintained well were included in the final analyses, resulting in a total of 44-74 runs used in the final analyses [Monkey K: 48 runs, mean (SEM) = 89.91% (0.55%); Monkey M: 44 runs, mean (SEM) = 86.48% (0.86%); Monkey P: 74 runs, mean (SEM) = 82.43% (0.84%)]. No significant differences in fixation performance were observed across the four stimulus types.

#### Brain Activity Measurements

Functional and anatomical MRI scans were carried out at the Beijing MRI Center for Brain Research (BMCBR). Before each task-based fMRI session, an exogenous contrast agent [monocrystalline iron oxide nanocolloid (MION)] was injected into the femoral or external saphenous vein (8 mg/kg) to increase the contrast-to-noise ratio and to optimize the localization of task-based fMRI signals [29]. Imaging data were collected in a 3T Siemens Prisma MRI scanner with a surface coil array (eight elements). For the task-based fMRI, forty-three 1.6-mm coronal slices (no gap) were acquired using single-shot interleaved gradient-recalled echo planar imaging. Imaging parameters were as follows: voxel size = 1.6 mm isotropic, field of view (FOV) = 128 mm × 128 mm; echo time (TE) = 17 ms; repetition time (TR) = 2 s; flip angle (FA) = 90°. For each run, 173 volumes were collected. rs-fMRI data were collected in sessions separate from the task-based fMRI. To maximize the generalizability of our findings, we included all subjects with available blood oxygenation level-dependent (BOLD) rs-fMRI and/or MION rs-fMRI data acquired during wakefulness. Notably, two monkeys provided both BOLD and MION data, and FC patterns derived from the two signal types were positively correlated (Fig. S11). For subjects with both MION and BOLD data, the BOLD data were utilized for the group-level analysis. Consequently, subjects with either BOLD or MION data were combined to obtain the group-level results. For each run, 164, 186, 250, or 500 volumes were collected. Approximately 500 volumes (from 3 runs of 164 volumes, 3 runs of 186 volumes, 2 runs of 250 volumes, or 1 run of 500 volumes) were used for the rs-fMRI analyses. See the imaging parameters for rs-fMRI detailed in Table S6. A low-resolution T2 anatomical scan was also acquired in each session to serve as an anatomical reference (voxel size = 0.625 mm × 0.625 mm × 1.5 mm; TE = 101 ms; TR = 11.200 s; FA = 126°). To facilitate alignment with the template, we also acquired high-resolution T1-weighted (T1w) whole-brain anatomical scans in separate sessions while the animals were anesthetized (see details below).

#### fMRI Data Analysis

Functional data were preprocessed using Analysis of Functional NeuroImages software (AFNI) [30]. Images were realigned to the volume with the minimum number of outliers. Then, the data were smoothed with a 2-mm full-width half-maximum Gaussian kernel. Signal intensity was normalized to the mean signal value within each run.

After preprocessing, for the task-based fMRI, we performed a single univariate linear model fit to estimate the response amplitude for each condition at each voxel. The model included a hemodynamic response predictor for each stimulus condition and regressors of no interest (baseline, movement parameters from realignment corrections, and signal drifts). A general linear model (GLM) and a MION kernel were used to model the hemodynamic response function (HRF) [29]. All task-based fMRI signals throughout the paper have been inverted so that an increase in signal intensity indicates an increase in activation.

For the rs-fMRI data, we performed a univariate linear regression to regress out ventricular and cerebral white matter signals to reduce confounding effects. The model also included nuisance regressors such as baseline, movement parameters from realignment corrections, and signal drifts. The residual time series from this model were then used to estimate functional connectivity.

#### Definition of Regions of Interest (ROIs)

Candidate ROIs were identified from the monkey_painful versus monkey_neutral contrast, following previous human studies [12, 31-34]. The Category × Condition interaction was subsequently assessed using run-wise ROI responses estimated as described below.

Due to subject-specific variations in signal-to-noise ratio (SNR) caused by the use of a surface coil, we applied individualized statistical thresholds to isolate discrete activation clusters (Monkey K: uncorrected $p < 0.001$; Monkeys M and P: uncorrected $p < 0.05$). For each subject, peak coordinates of these clusters were determined and assigned to anatomical regions based on level 4 of the Cortical Hierarchy Atlas of the Rhesus Macaque (CHARM). Regions showing consistent significant activation across all three monkeys were then used for subsequent ROI analyses.

To avoid double dipping, we estimated ROI responses using leave-one-run-out analyses [35]. For each subject with n runs, voxels were selected from $n - 1$ runs using the monkey_painful versus monkey_neutral contrast (uncorrected $p < 0.1$). The median time series across these voxels in the held-out run was then analyzed using a GLM [36]. This procedure was repeated until each run had been held out once. To constrain the location of voxel selection across iterations [37], selection was restricted to the intersection of a 4-mm-radius sphere centered on the cluster center of mass identified using all runs and the corresponding CHARM level-4 anatomical region [38, 39].

ROI effects were assessed using a fixed-effects approach [36, 40, 41], given the limited number of animals available for population-level random-effects inference [42]. Multiple comparisons were controlled using false discovery rate (FDR) correction.

No consistent interhemispheric differences were detected. Consequently, data from both hemispheres were combined when an ROI was located bilaterally. For certain ROIs, activations were limited to one hemisphere in some monkeys. These ROIs included the insula in both monkeys M and P (Fig. 3B), the lat_belt in monkey M (Fig. S2B), and the SI (Fig. 3C), caudal_vlPFC (Fig. S2A), as well as STSf (Fig. S2C) in monkey P. For these regions, only the data from the activated hemisphere were analyzed. Note that, to facilitate within-hemisphere connectivity analyses in both rs-fMRI and dMRI data, we lowered the threshold for regions used in the monkey–human comparison that were unilaterally activated to define contralateral regions. Including these lower-threshold regions in the ROI analyses did not affect the results (Fig. S12).

Group-level ROI coordinates were derived from overlapping activation maps across the three task-fMRI macaques. For all regions except the left insula, each individual map was thresholded at uncorrected $p < 0.36$, corresponding to an approximate joint probability of 0.047 ($0.36^3$) under the assumption of independence. For the left insula, a slightly more liberal threshold corresponding to a joint probability of 0.06 was used to identify an overlapping cluster. These thresholds were used for ROI localization rather than statistical inference. The centers of mass of the resulting clusters (Table S2) were used to define group-level macaque ROIs for subsequent cross-species comparisons of connectivity and network organization.

#### Monkey dMRI Data Acquisition

To reduce motion artifacts, macaques were placed under general anesthesia during the dMRI scanning process. The macaques were premedicated with atropine (0.05 mg/kg, i.m.) and then administered ketamine (10 mg/kg, i.m.). Anesthesia was maintained throughout the scanning session with continuous intravenous propofol (1:5 in 5% glucose) at a rate of 15 mg/kg/h. To ensure the effectiveness of the anesthesia, we monitored end-tidal carbon dioxide (ETCO2) levels and respiratory rates using a MR-compatible monitoring system. Furthermore, to prevent hypothermia, the animals were covered with a blanket during the scanning procedure. At both centers, diffusion weighting was applied using b-values of 1000 and 2000 $s/mm^2$ across 64 directions, including one non-diffusion-weighted (b0) image. The opposite phase encoding dMRI images were also collected for magnetic susceptibility distortion correction.

##### ***IBP***

Imaging data were acquired using a 3T Siemens Prisma MRI scanner equipped with a custom-designed four-element surface coil array. High-resolution T1w and T2-weighted (T2w) whole-brain anatomical images were obtained for each monkey. T1w images were acquired using a magnetization-prepared rapid gradient echo (MPRAGE) sequence (voxel size = 0.5 mm isotropic; TE = 2.84 ms; TR = 2200 ms; FA= 8°; FOV = 128 mm × 128 mm), while T2w images were acquired using a Sampling Perfection with Application optimized Contrasts using different flip-angle Evolutions (SPACE) sequence (voxel size = 1.0 mm isotropic; TE = 392 ms; TR = 3200 ms; FOV = 128 mm × 128 mm). The scan parameters for dMRI scans were as follows: voxel size = 1.2 mm isotropic; TR = 6720 ms, TE = 81 ms, FA = 90°, FOV = 120 mm × 120 mm.

##### ***KIZ***

Imaging data were obtained utilizing a 12-channel head coil at a 3.0 T UMR790 MRI scanner (United Imaging, Shanghai). High-resolution T1w and T2w whole-brain anatomical images were acquired for each monkey. T1w images were obtained using a 3D T1w fast spoiled gradient echo (gre_fsp) sequence (voxel size = 0.5 mm isotropic; TE = 5.6 ms; TR = 13.01 ms; FA= 8°; FOV = 96 mm × 80 mm), while T2w images were collected with a fast spin echo (fse_mx) sequence (voxel size = 0.5 mm isotropic; TE = 396.48 ms; TR = 3400 ms; FA = 59°; FOV = 96 mm × 80 mm). The dMRI imaging parameters were as follows: voxel size = 1.0 mm isotropic; TR = 7740 ms, TE = 90 ms, FA = 90°, FOV = 96 mm × 96 mm.

#### Monkey dMRI Data Preprocessing

For monkeys, the dMRI images were processed using the HCP-NHP diffusion pipeline (https://github.com/Washington-University/NHPPipelines) [43]. The preprocessing steps were consistent with those applied to the human dMRI data (see the details below).

#### Meta-Analysis of Empathy for Body-Related Pain in Humans

Studies included in the present meta-analysis were identified through systematic searches of the PubMed and Web of Science databases using the search string “(pain OR painful) AND (empathy OR empathic) AND (fMRI OR “functional magnetic resonance imaging”) AND (hand OR body OR limb OR arm),” covering literature up to July 2025. To minimize the risk of missing relevant literature, we also conducted supplementary hand searching [44], including screening reference lists of included studies and performing backward/forward citation tracking. This process identified an additional six eligible articles. Twenty-two studies met the following inclusion criteria:

(A) Only original research articles employing fMRI to investigate pain empathy were included.

(B) Only studies involving healthy adults were included, including healthy control groups from patient studies. Studies involving specialized manipulations (e.g., placebo analgesia) in healthy participants were excluded to minimize confounding effects.

(C) Studies were required to use body-related stimuli (e.g., hands or limbs) in observational paradigms; facial stimuli and tasks primarily requiring explicit pain-intensity judgments or self-referential perspective taking were excluded.

(D) Studies that reused existing datasets or did not report standardized coordinates were excluded. Only studies reporting coordinates from the whole-brain analysis in standard Montreal Neurological Institute (MNI) or Talairach space were included.

Analyses were conducted using the updated activation likelihood estimation (ALE) algorithm implemented in GingerALE (version 3.0.2) [45-48]. This algorithm assesses whether converging foci across studies occur more frequently than expected by chance. The threshold for ALE scores was set at $p < 0.05$ [family-wise error (FWE) corrected for multiple comparisons, with 1000 threshold permutations and a cluster-forming voxel-level threshold of $p < 0.001$], according to the previous studies [45]. The results were visualized using BrainNet Viewer [49]. Anatomical labelling was assigned based on Talairach Daemon [50] associated with the peak coordinates provided by GingerALE.

#### Human rs-fMRI Data Acquisition

All participants were scanned on a customized Siemens 3T Skyra scanner with a multiband sequence. Four rs-fMRI runs were collected for each participant over two sessions (Rest1 and Rest2) on two different days. In our study, we included only the rs-fMRI data from Rest1. rs-fMRI data were acquired using a gradient-echo echo-planar imaging (EPI) sequence (voxel size = 2.0 mm isotropic; TE = 33.1 ms; TR = 720 ms; FA = 52°; FOV = 208 mm × 180 mm). The data were acquired with both left-right (LR) and right-left (RL) phase encoding directions, each consisting of 1200 volumes.

#### Human rs-fMRI Data Preprocessing

Preprocessed data using the HCP minimal pipeline available on the HCP website were used directly [51]. Briefly, data were denoised with ICA-FIX (Independent Component Analysis followed by FMRIB’s ICA-based X-noiseifier) and spatially smoothed with a 2 mm Gaussian kernel.

#### Human dMRI Data Acquisition

The data were acquired using a 3T Siemens Skyra scanner with a 32-channel head coil. T1w images were obtained using the 3D magnetization prepared rapid gradient echo (MPRAGE) sequence (voxel size = 0.7 mm isotropic; TE = 2.14 ms; TR = 2400 ms; FA = 8°; FOV = 224 mm × 224 mm), while T2w images were acquired using a 3D T2-SPACE sequence (voxel size = 0.7 mm isotropic; TE = 565 ms; TR = 3200 ms; FA: variable; FOV = 224 mm × 224 mm). dMRI images were collected using a spin-echo EPI sequence (voxel size = 1.25 mm isotropic; TE = 89.5 ms; TR = 5520 ms; FA = 78°; FOV = 210 mm × 180 mm; b-values = 1000, 2000, and 3000 $s/mm^2$), with approximately 90 diffusion-encoding directions per shell and 18 b = 0 acquisitions for each phase-encoding polarity.

#### Human dMRI Data Preprocessing

The HCP dMRI images were preprocessed prior to analysis by the protocols that were previously described in detail [51, 52]. The preprocessing pipeline involved the following steps: (1) B0 intensity normalization; (2) EPI distortion correction using the topup toolbox [53, 54] in FMRIB’s Software Library (FSL) (version 6.0.5); (3) correction for eddy currents and subject motion with the eddy toolbox in FSL [55]; and (4) alignment of dMRI images to T1w images via boundary-based registration.

#### Surface-Based ROI Construction with Anatomical Constraints

Following the identification of individual- and group-level ROI coordinates in macaques via task-based fMRI and ROI coordinates in humans via meta-analysis, we applied a surface-based approach to maintain anatomical specificity and ensure comparable ROI sizes across species. For human ROIs identified unilaterally in the meta-analysis, the corresponding contralateral ROIs were defined by mirroring their coordinates across the midsagittal plane. Connectivity analyses focused on five bilateral regions: the ACC, insula, SI, IPL, and PM.

For each identified ROI, we mapped the coordinate onto the cortical mid-surface and identified the nearest vertex. Given the medial location of the ACC activation in macaques, the same activation coordinate was used to identify the nearest vertex on the cortical mid-surface of each hemisphere. Then, concentric seed ROIs with varying geodesic radii were defined around each selected vertex on the cortical surface using the wb_command -metric-dilate tool. These seed ROIs were intersected with anatomical atlases (i.e., the CHARM atlas for macaques and the BrainNetome Atlas (BNA) for humans) to generate anatomically constrained ROIs. The geodesic radius was iteratively adjusted across ROIs so that, after projecting the surface-based ROIs into volume space, the resulting volumetric ROIs contained approximately matched voxel counts. This procedure ensured that volumetric ROI sizes were consistent across different regions within each species and made comparable across species by adjusting for differences in brain size, while preserving anatomical specificity.

#### Functional Connectome Construction

For each subject, functional connectivity was defined as the Fisher z-transformed Pearson correlation between the mean time series of all pairs of predefined ROIs. For monkeys, because the runs were shorter than those in the human dataset, data from different runs were concatenated first before calculating Pearson correlations and Fisher z transformations. For humans, functional connectivity matrices were calculated separately for each of the two phase-encoding runs; the correlations from each run were Fisher z-transformed before the two matrices were averaged. The resulting $10 \times 10$ matrices (5 ROIs per hemisphere × 2 hemispheres) had their diagonal elements set to zero to exclude self-connections.

#### Structural Connectome Construction

Tissue response functions were estimated from preprocessed dMRI data using dwi2response in MRtrix3 (version 3.0.3; https://www.mrtrix.org/). Fiber orientation distributions (FODs) were estimated using constrained spherical deconvolution with dwi2fod [56]. Whole-brain probabilistic tractography was performed by seeding at the gray matter–white matter interface within the anatomically constrained tractography framework [56-59]. Ten million streamlines were generated per macaque and 20 million per human participant. Spherical-deconvolution Informed Filtering of Tractograms 2 (SIFT2) [60] was used to estimate weights for all generated streamlines by fitting their contributions to the FOD-derived fiber densities. Structural connectivity matrices were constructed using tck2connectome with the SIFT2-derived weights and scaled using the subject-specific

SIFT proportionality coefficient (sift_mu) [61]. The -zero_diagonal option was used to set diagonal entries to zero.

#### Cross-Species Comparison of Functional and Structural Connectivity

Following previous cross-species connectome comparisons [62], we quantified connectivity similarity by directly comparing human and macaque connectivity matrices. For each participant, the functional and structural connectivity matrices were separately z-score normalized across all matrix entries. The normalized matrices were averaged within each species and dataset [63]. This normalization was used only for cross-species connectivity comparisons, not for node strength, nodal efficiency or structure–function coupling (SFC). The lower-triangular off-diagonal entries of each species-level matrix were vectorized, yielding 45 unique connections among the 10 nodes. Cross-species similarity was quantified using Spearman’s rank correlation between the resulting vectors. The main analyses used group-level ROIs in nine IBP macaques and 68 human participants, all with both FC and SC data. Supplementary group-ROI analyses included the original three macaques for both modalities and the independent KIZ cohort and combined dataset for structural connectivity. We additionally examined individually defined ROIs in the three task-fMRI macaques as a supplementary cross-species comparison.

#### Graph-Theoretical Analysis

To characterize the regional organization of the empathy-related network, we applied graph-theoretical analyses to individual structural and functional connectivity matrices. The main analyses used group-level ROIs in the nine IBP macaques with both modalities and the same 68 human participants. Supplementary analyses used group-level ROIs in the three task-fMRI macaques and the expanded structural dataset.

Node strength, reflecting the total strength of a region’s direct connections within the selected network, was calculated from each participant’s $10 \times 10$ structural or functional connectivity matrix using NetworkX [64]. Negative functional connectivity weights were set to zero. For each cohort and connectivity modality (SC or FC), only connections with positive weights in at least 75% of participants were retained. For each node, strength was calculated as the sum of the retained connection weights.

Nodal efficiency, which reflects a region’s potential for efficient communication with the rest of the network, was calculated on the same 75% consistency-filtered, undirected weighted matrices using NetworkX [64]. For each retained edge, length was defined as the reciprocal of its positive weight. Each node’s efficiency was the mean inverse weighted shortest-path length to the other nine nodes, with unreachable nodes contributing zero.

#### Structure–Function Coupling

Regional SFC was calculated for each participant as Spearman’s rank correlation between the structural and functional connectivity profiles of each node [65]. These analyses used the original individual connectivity matrices, without the z-score normalization applied in cross-species comparisons or the 75% connection-consistency filtering used for node strength and nodal efficiency. Only corresponding connections with nonzero weights in both matrices were retained. The signs of functional connectivity weights were preserved. Higher SFC values indicated greater correspondence between a region’s structural and functional connectivity profiles.

#### Statistical Analysis of Nodal Measures

Within-species regional differences were assessed separately for each dataset and measure using Gaussian generalized linear mixed-effects models fitted with fitglme in MATLAB R2021a (Statistics and Machine Learning Toolbox, version 12.1). Models included ROI, hemisphere, and their interaction as fixed effects, with random intercepts for participant and participant-by-ROI to account for repeated measurements. The dependent measures were unnormalized node strength, weighted nodal efficiency, and Fisher z-transformed SFC values. Parameters were estimated by maximum likelihood using the Laplace approximation. Center was additionally included as a fixed effect in the combined-center structural connectivity analysis. Left- and right-hemisphere measurements were entered separately into the model. Ten pairwise ROI contrasts were evaluated using Wald F tests with residual degrees of freedom. The resulting $p$ values were adjusted within each model using the Benjamini–Hochberg false discovery rate procedure (FDR-corrected $p < 0.05$). For visualization, nodal values were averaged across hemispheres within each participant, and SFC was displayed as the untransformed Spearman coefficient.

### Supplementary Figures

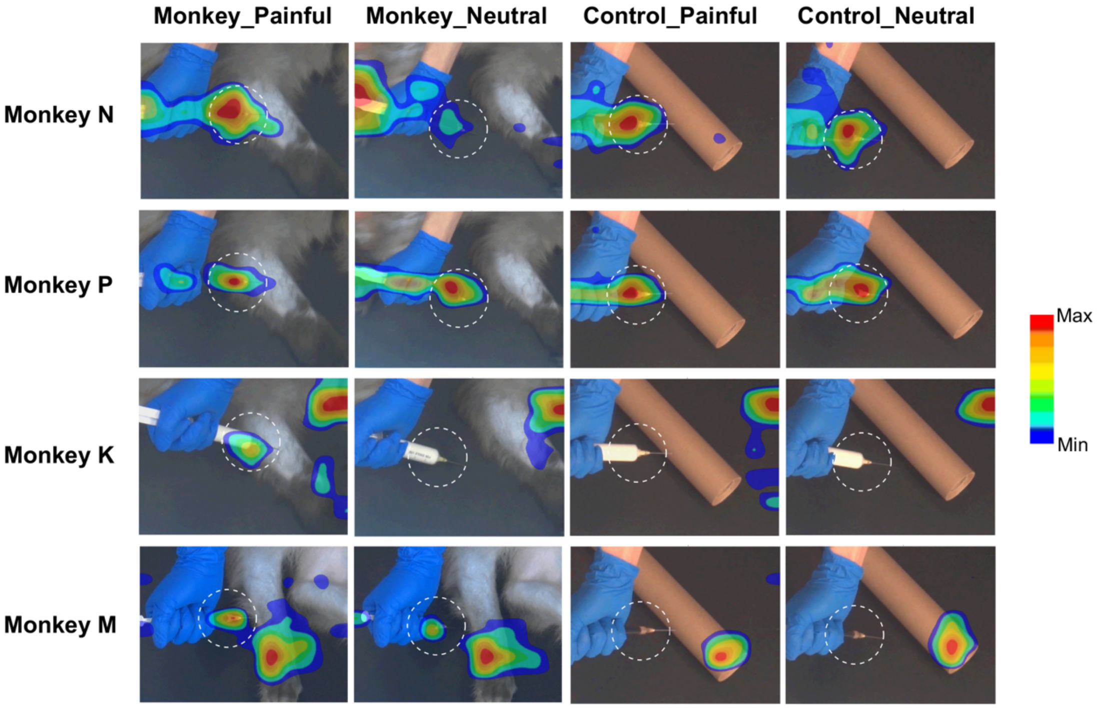


**Fig. S1. Gaze Heatmaps for Four Macaques under Painful and Neutral Conditions.**

Heatmaps were generated using Gaussian kernel density mapping. The area of interest (AOI) is indicated by a white dashed circle.

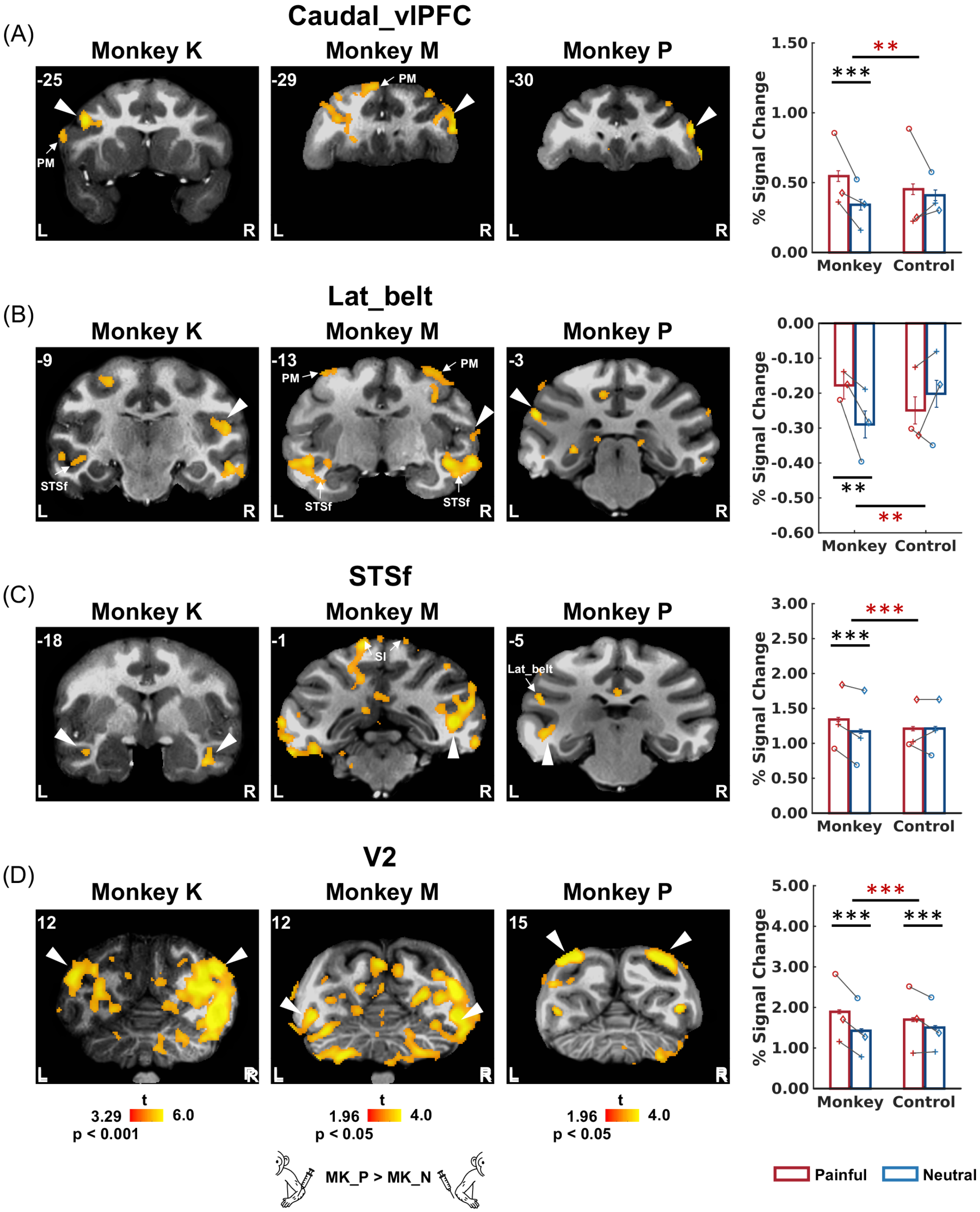



**Fig. S2. Task-based fMRI Responses to Painful versus Neutral Stimuli beyond Core Empathy-Related Brain Regions.**

Task-based fMRI responses to monkey_painful (MK_P) versus monkey_neutral (MK_N) stimuli are shown in coronal slices at the peak of secondary empathy-related ROIs for three monkeys (K, M, P). The anterior/posterior position of each slice is noted at the top left corner (mm relative to the interaural canal). ROI names are listed at the top of each row:

caudal_vlPFC (A), lat_belt (B), STSf (C), and V2 (D). ROI locations are highlighted by solid white triangles, while white arrows denote other identified regions. Most clusters appeared bilaterally. Activations appear predominantly unilateral in the figure due to the slice selection. Notably, the lat_belt activations in Monkey M, as well as the caudal vlPFC activations in Monkey P, were confined to the right hemisphere, whereas the STSf activations in Monkey P were confined to the left hemisphere. Adjacent plots show brain responses to painful and neutral conditions for both monkey and control object stimuli (mean ± SEM). Circular, cross, and diamond markers represent monkeys K, M, and P, respectively. Black asterisks indicate a significant difference between painful and neutral conditions, and red asterisks denote a significant interaction between Category (monkey vs. object) and Condition (painful vs. neutral). **, $p < 0.01$; ***, $p < 0.001$, FDR corrected. CR_P, control_painful; CR_N, control_neutral. Caudal_vlPFC: caudal ventrolateral prefrontal cortex; lat_belt: lateral belt areas; STSf: fundus of the superior temporal sulcus; V2: visual area 2.

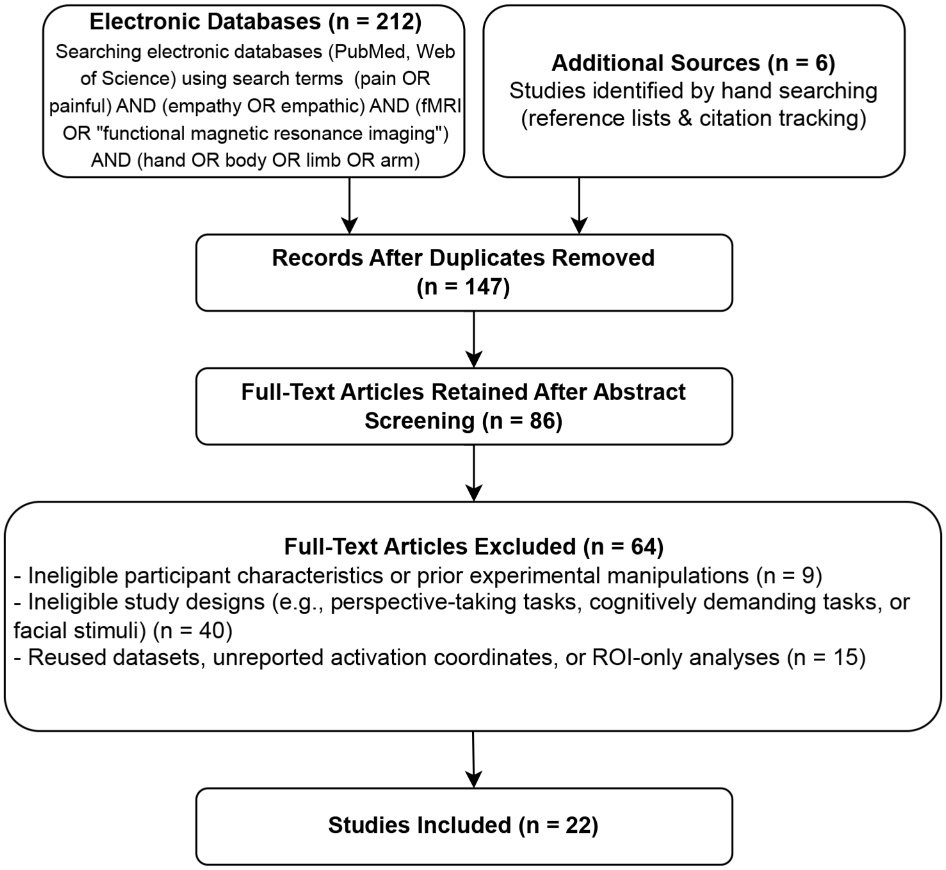


**Fig. S3. Flow Diagram Illustrating the Literature Search and Study Screening Process for the Meta-Analysis.**

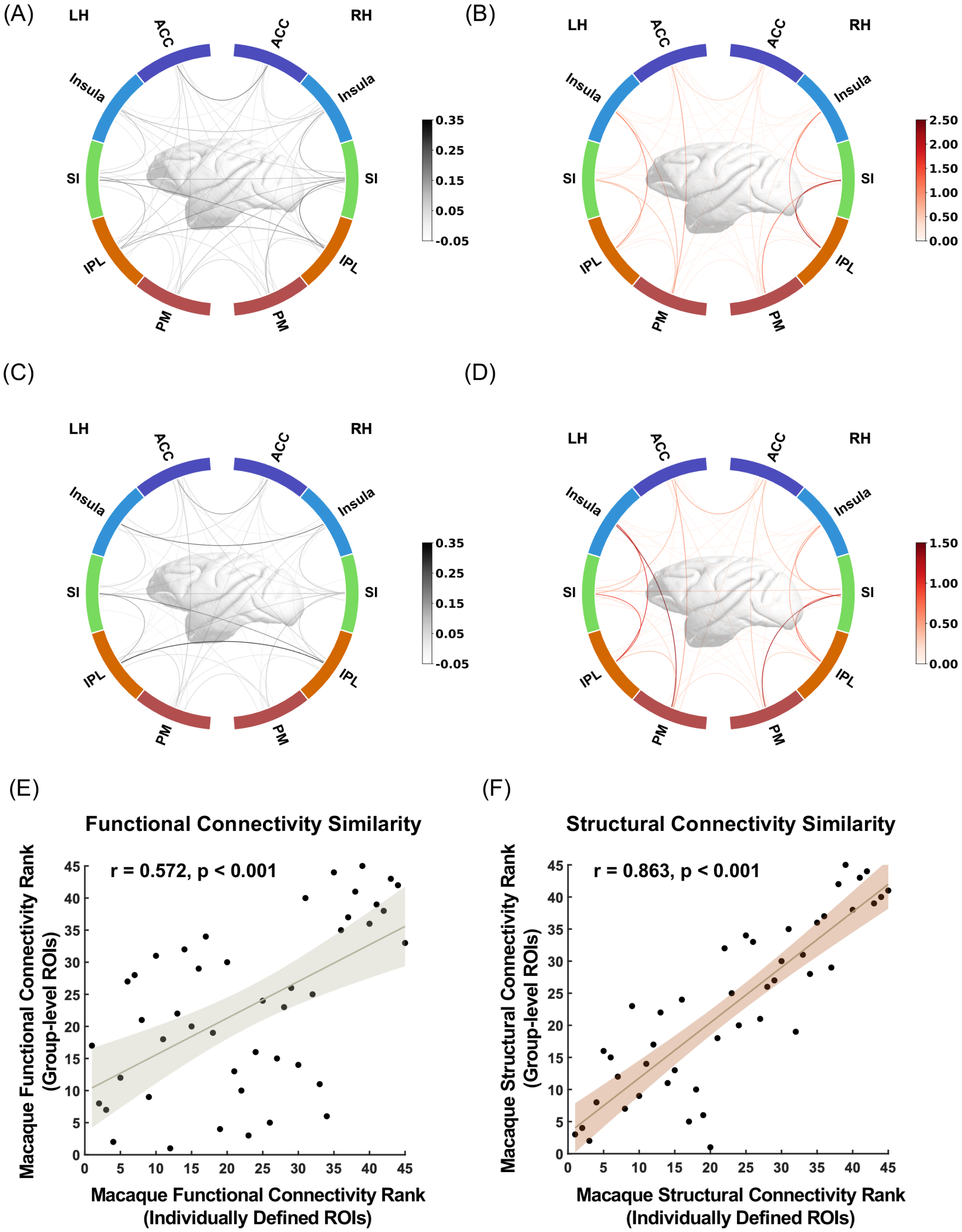


**Fig. S4. Functional and Structural Connectivity within the Empathy Network: Individual vs. Group-Level ROIs.**

(A–B) Circular plots illustrating functional (A) and structural (B) connectivity within the empathy network, derived from individually defined ROIs in the three macaques that participated in the task-based fMRI experiment. (C–D) Corresponding functional (C) and structural (D) connectivity plots derived from group-level ROIs in the same three macaques. The color intensity of the connections indicates connection strength, with FC weights expressed as Fisher z-transformed Pearson correlation coefficients. (E–F) Spearman’s correlations between connectivity patterns obtained from individual-level and group-level ROIs in the same three macaque subjects: (E) functional connectivity; (F) structural connectivity. Each point in the scatterplots represents the rank of the connection between one pair of brain regions. The solid line indicates the line of best fit, and the shaded area represents the 95% confidence interval.

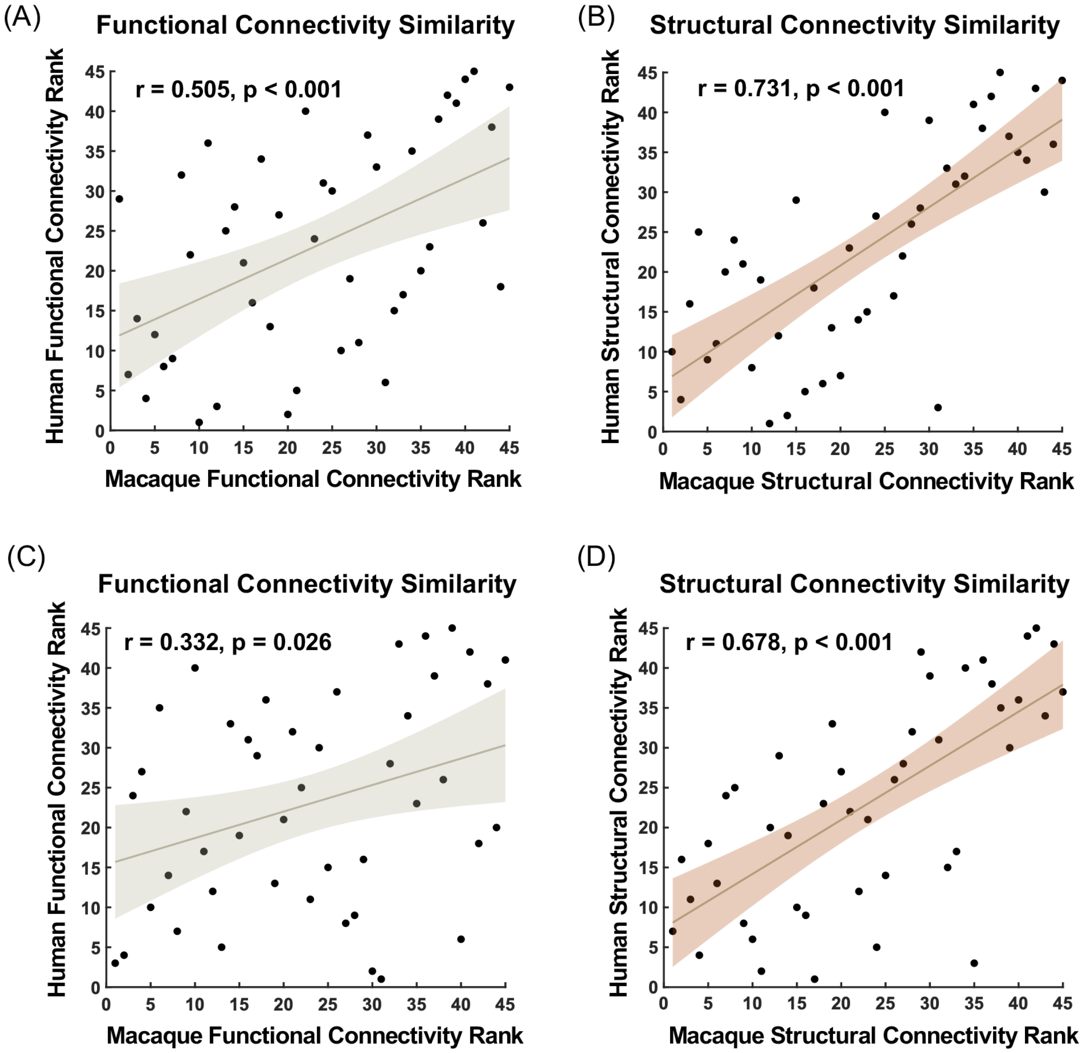


**Fig. S5. Cross-Species Comparison of Functional and Structural Connectivity Using Individual and Group-Level Macaque ROIs.**

(A–D) Cross-species Spearman correlations of functional (A, C) and structural (B, D) connectivity between humans and the three task-fMRI macaques, using individual macaque ROIs (A, B) or group-level macaque ROIs (C, D). Human ROIs were derived from the meta-analysis throughout. Each point in the scatterplots represents the rank of the connection between one pair of brain regions. The solid line indicates the line of best fit, and the shaded area represents the 95% confidence interval.

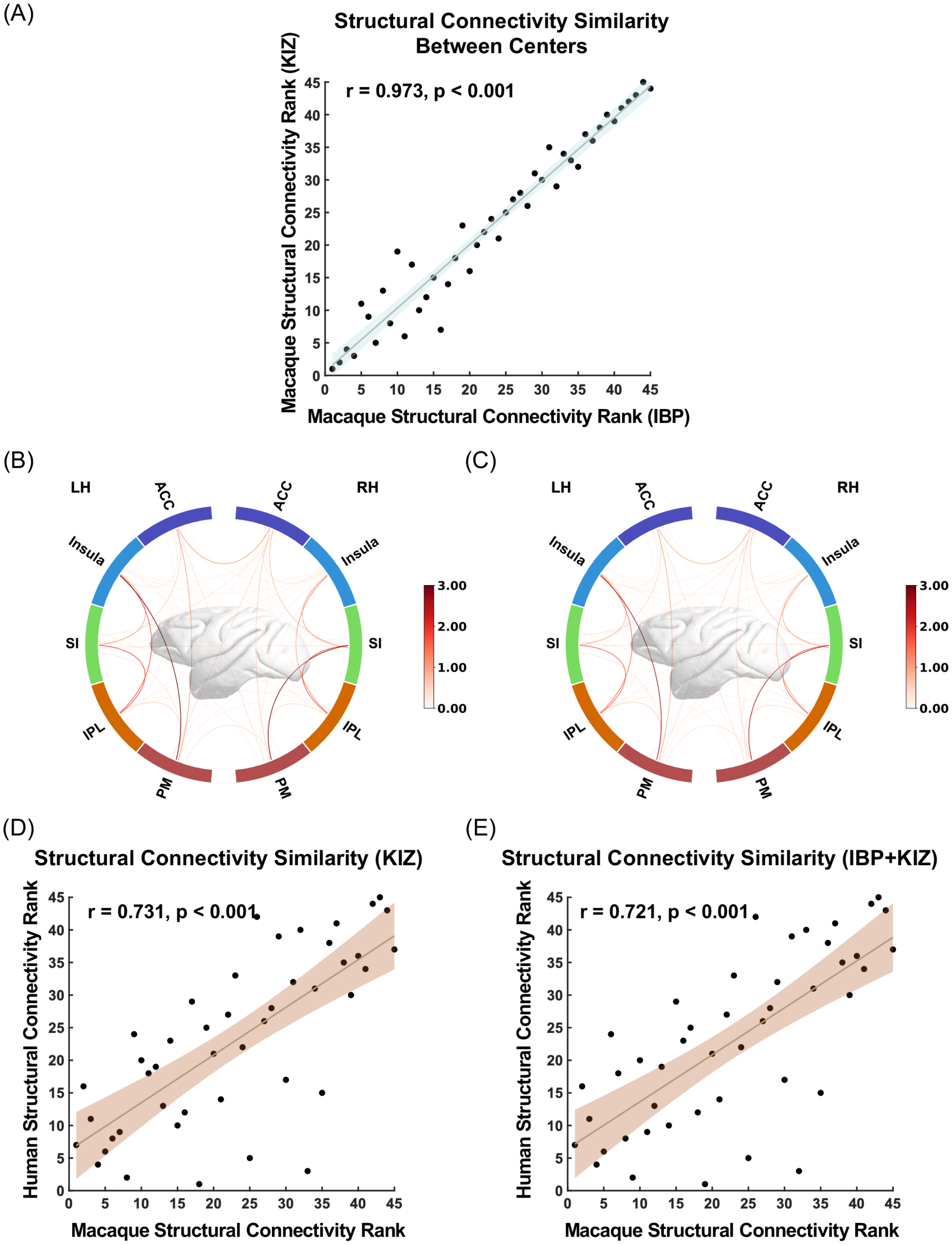



**Fig. S6. Cross-Center and Cross-Species Comparison of Structural Connectivity within the Group-Level Empathy Network.**

(A) Spearman’s correlations between structural connectivity within the group-level empathy network in macaques collected at KIZ and IBP. (B–C) Circular plots illustrating structural connectivity within the group-level empathy network, derived from macaques collected at KIZ (B) and from combined macaques collected at both IBP and KIZ (C). The color intensity of the connections indicates connection strength. (D–E) Spearman’s correlations between structural connectivity based on group-level ROIs in macaques (D: KIZ macaques; E: combined IBP and KIZ macaques) and ROIs from the meta-analysis in humans. Each point in the scatterplots represents the rank of the connection between one pair of brain regions. The solid line indicates the line of best fit, and the shaded area represents the 95% confidence interval.

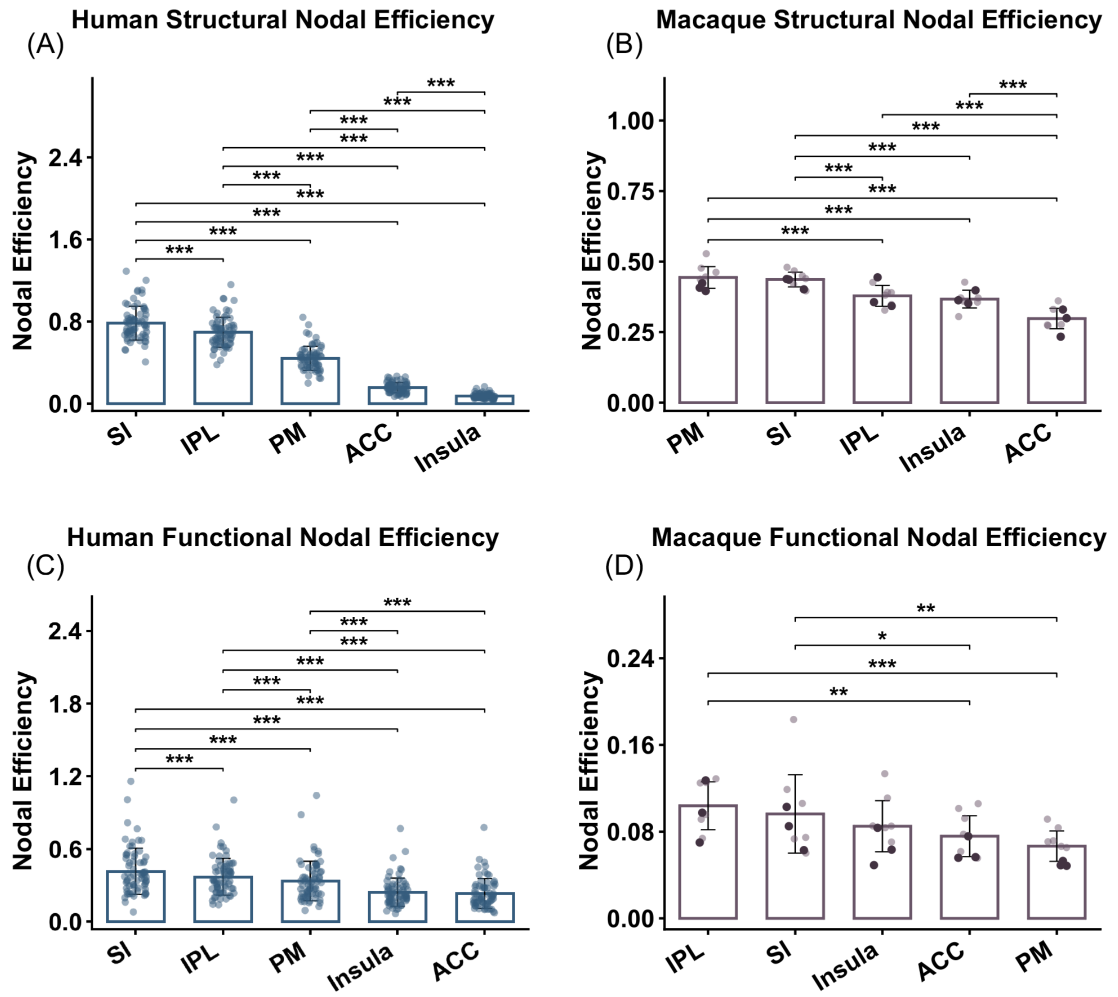


**Fig. S7. Nodal efficiency in humans and macaques.**

Structural nodal efficiency in (A) humans ($n = 68$) and (B) macaques ($n = 9$); functional nodal efficiency in (C) humans ($n = 68$) and (D) macaques ($n = 9$). Points represent participant-level bilateral means; bars and error bars indicate mean ± SD. In the macaque panels, darker points indicate the three task-fMRI macaques. Statistics were performed on hemisphere-level observations using mixed-effects models. Brackets indicate significant pairwise ROI comparisons after Benjamini–Hochberg FDR correction; nonsignificant comparisons are omitted. *$p < 0.05$, **$p < 0.01$, ***$p < 0.001$. ACC, anterior cingulate cortex; SI, primary somatosensory cortex; IPL, inferior parietal lobule; PM, premotor cortex.

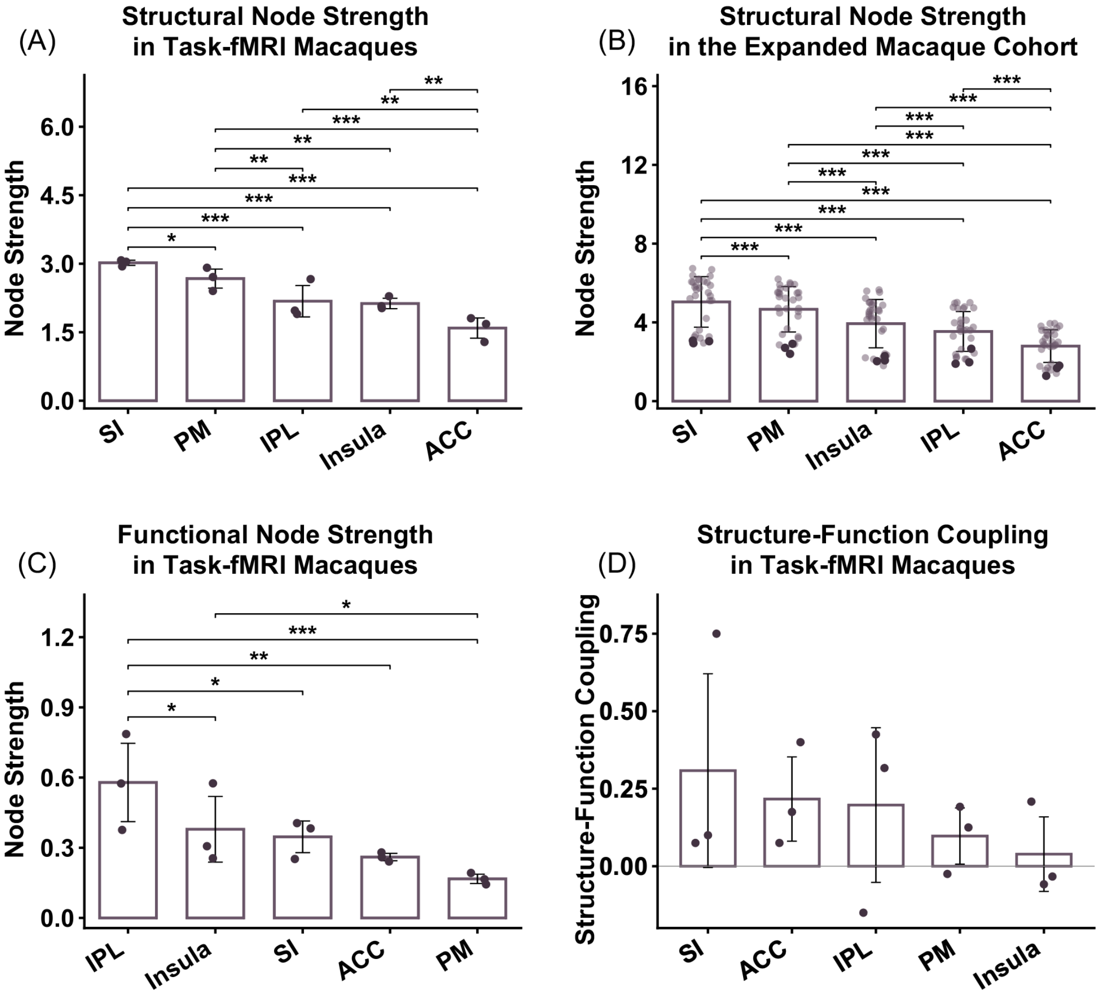


**Fig. S8. Node strength and structure–function coupling across macaque cohorts.**

(A) Structural node strength in the three task-fMRI macaques; (B) structural node strength in the expanded macaque cohort (n = 31); (C) functional node strength in the three task-fMRI macaques; and (D) regional SFC in the three task-fMRI macaques. Points represent bilateral means for individual macaques; bars and error bars show mean ± SD. In panel B, darker points indicate the three task-fMRI macaques. Brackets indicate significant pairwise region-of-interest (ROI) comparisons after Benjamini–Hochberg false discovery rate (FDR) correction; nonsignificant comparisons are omitted. *, $p < 0.05$; **, $p < 0.01$; ***, $p < 0.001$. ACC, anterior cingulate cortex; SI, primary somatosensory cortex; IPL, inferior parietal lobule; PM, premotor cortex.

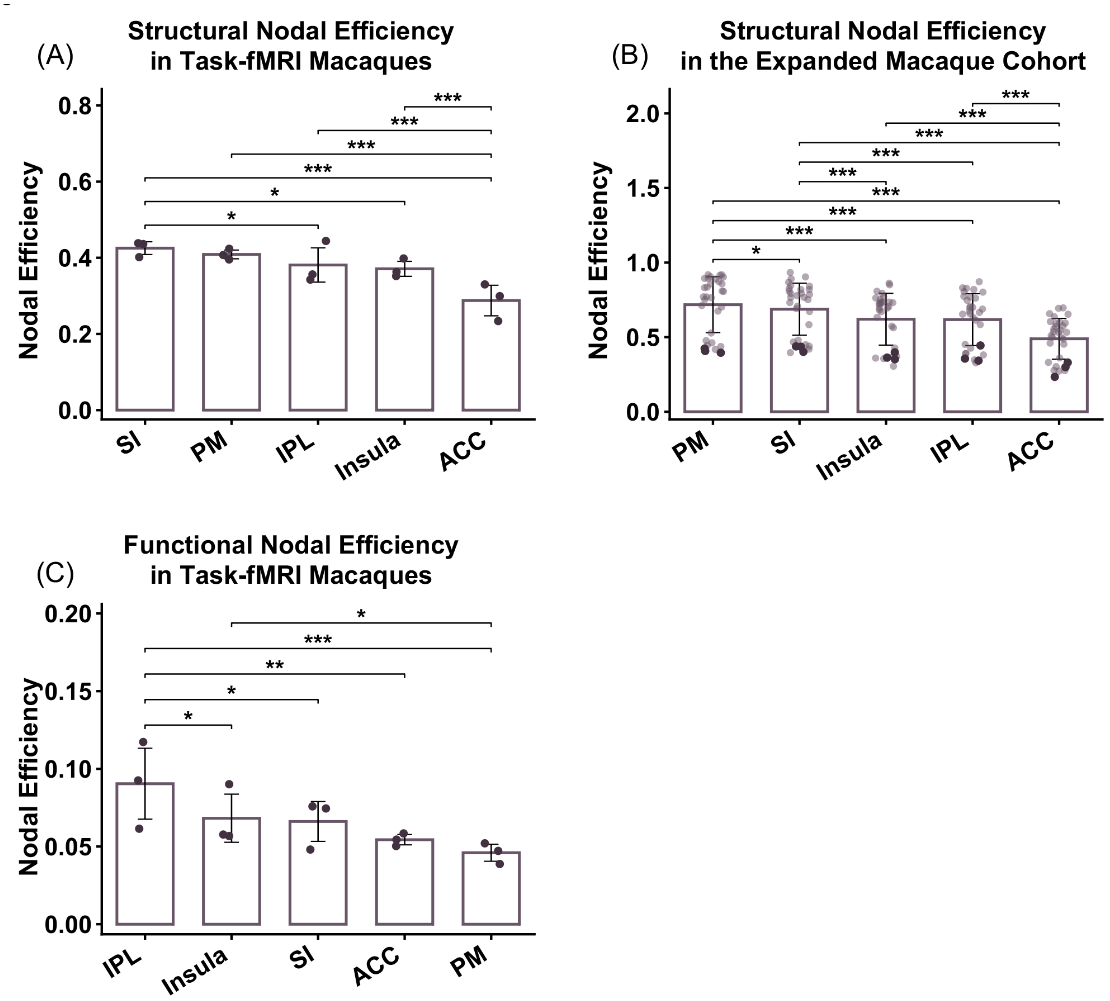


**Fig. S9. Nodal efficiency across macaque cohorts.**

(A) Structural nodal efficiency in the three task-fMRI macaques; (B) structural nodal efficiency in the expanded macaque cohort (n = 31); (C) functional nodal efficiency in the three task-fMRI macaques. Points represent bilateral means for individual macaques; bars and error bars show mean ± SD. Darker points indicate the three task-fMRI macaques. Brackets indicate significant pairwise region-of-interest (ROI) comparisons after Benjamini–Hochberg false discovery rate (FDR) correction; nonsignificant comparisons are omitted. *, $p < 0.05$; **, $p < 0.01$; ***, $p < 0.001$. ACC, anterior cingulate cortex; SI, primary somatosensory cortex; IPL, inferior parietal lobule; PM, premotor cortex.

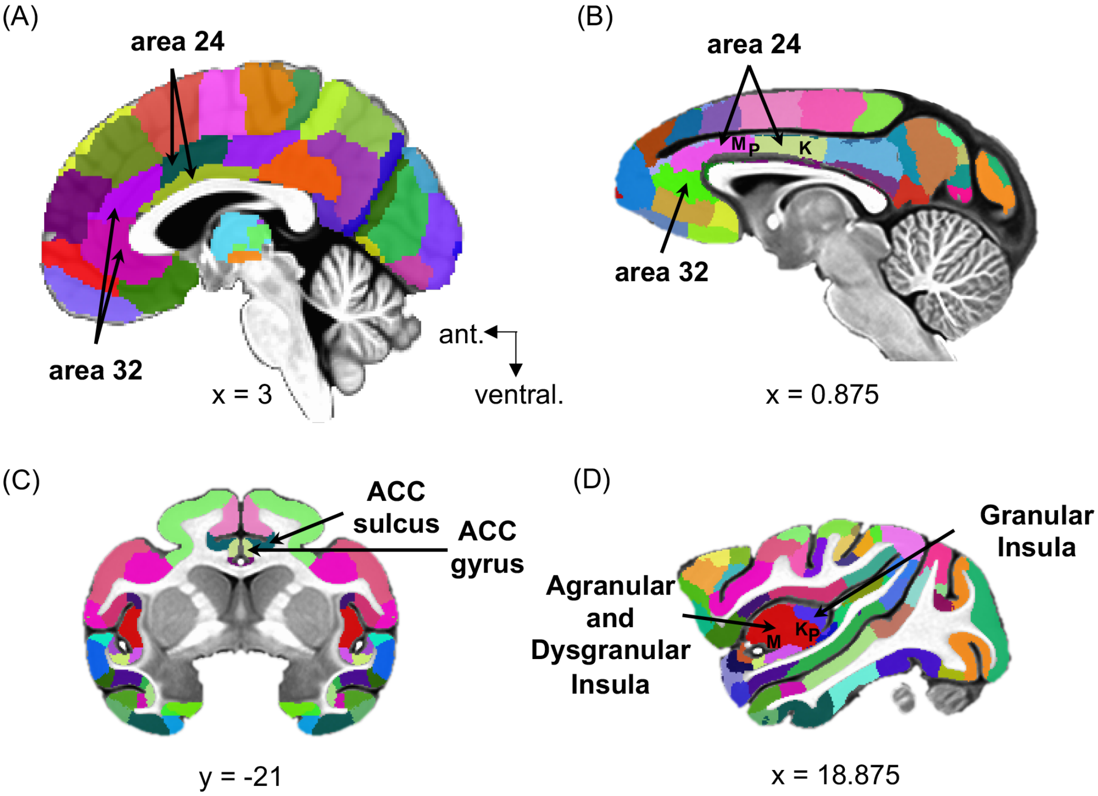


**Fig. S10. Subregional Organization of the ACC and Insula.**

(A-B) Schematic representations of areas 24 and 32 in humans (A) and macaques (B). (C) Illustration of sulcal and gyral subdivisions within area 24 in the macaque brain. (D) Schematic representation of insular subregions, including the combined agranular and dysgranular insula and the granular insula. Human regions were defined using the Brainnetome (BNA) atlas, whereas macaque regions were defined using the CHARM atlas at Level 6 to capture fine-grained subdivisions. Slice positions are indicated at the bottom of each panel. Subregion locations are denoted by black triangles. The black letters K, M, and P indicate the centers of activation for the three macaques.

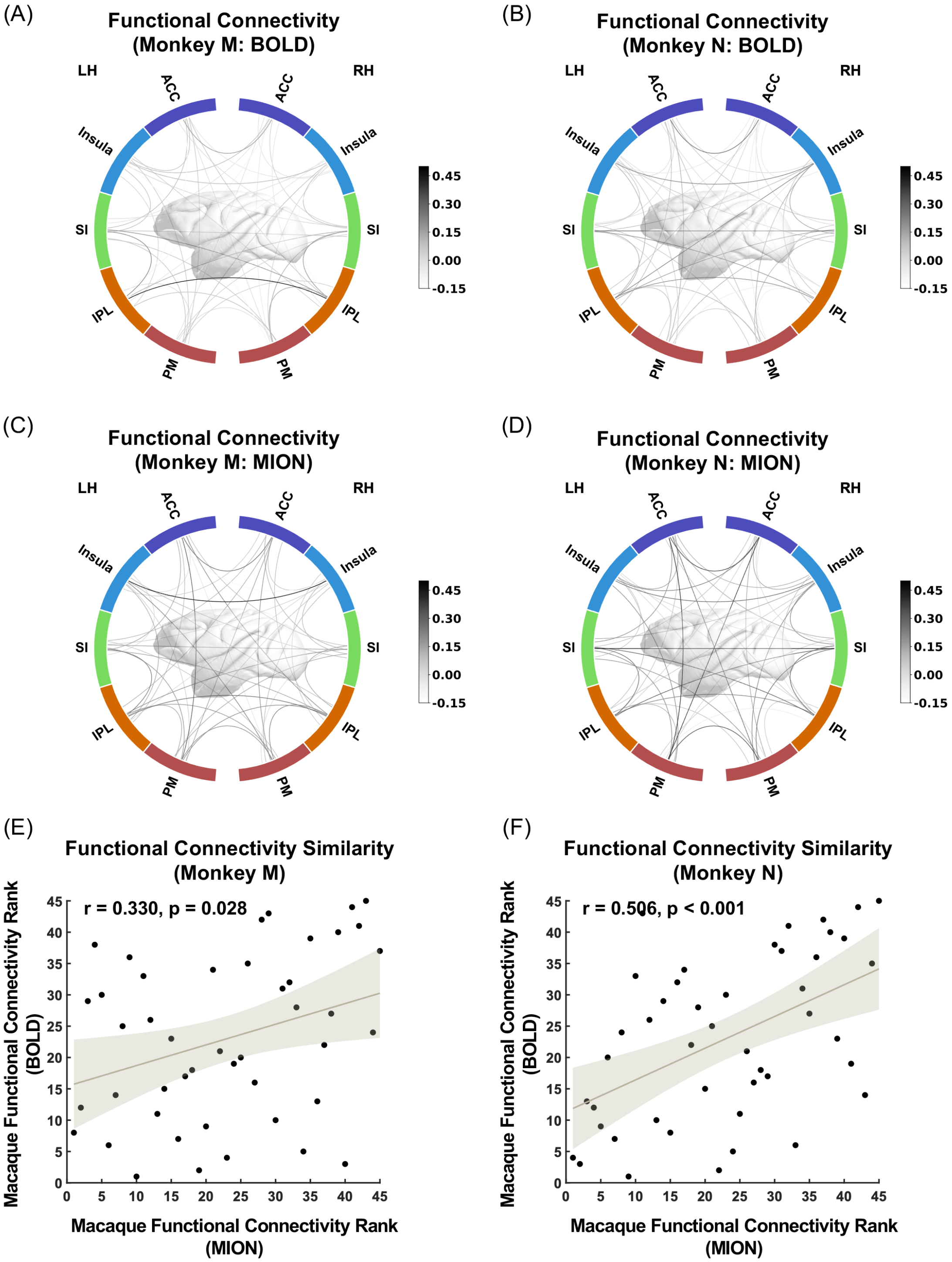



**Fig. S11. Comparison of Functional Connectivity within Core Empathy-Related Brain Regions Based on Blood Oxygenation Level-Dependent (BOLD) Versus Monocrystalline Iron Oxide Nanocolloid (MION) Signals.**

(A–B) Circular plots illustrating functional connectivity within the group-level empathy network, derived from blood oxygenation level-dependent (BOLD) signals of Monkey M (A) and Monkey N (B). (C–D) Circular plots illustrating functional connectivity within the same network, derived from monocrystalline iron oxide nanocolloid (MION) signals of Monkey M (C) and Monkey N (D). The color intensity of the connections indicates Fisher z-transformed correlation coefficients. (E–F) Spearman’s correlations between functional connectivity based on BOLD and MION signals for Monkey M (E) and Monkey N (F). Each point in the scatterplots represents the rank of the connection between one pair of brain regions. The solid line indicates the line of best fit, and the shaded area represents the 95% confidence interval.

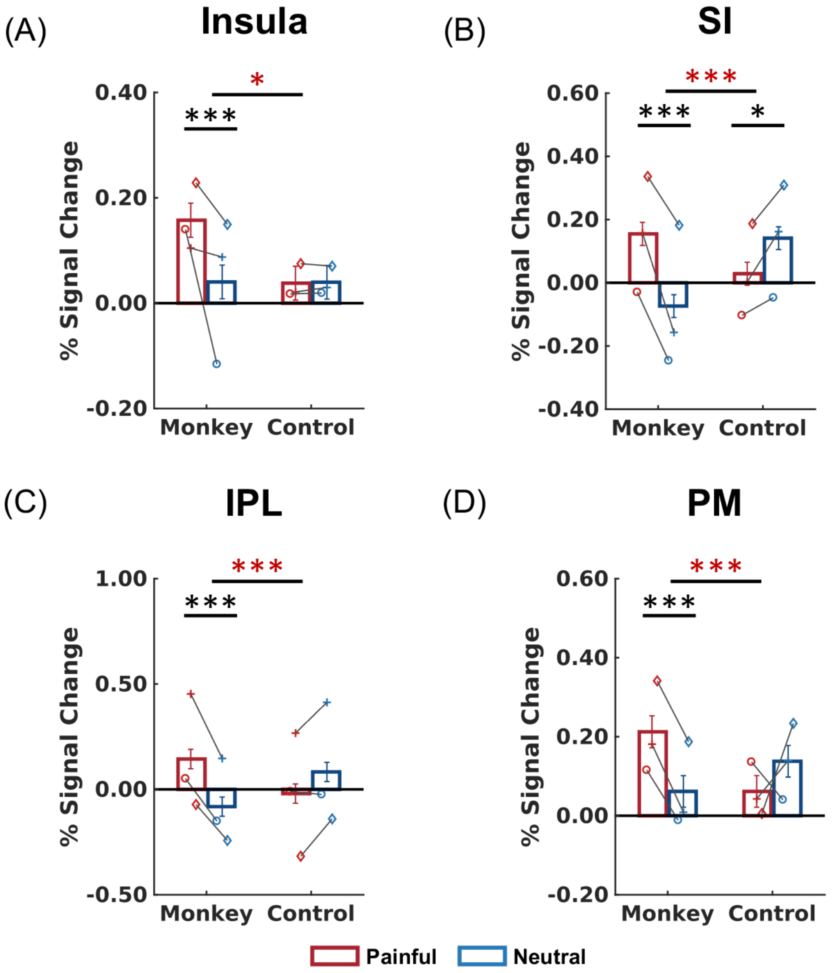


**Fig. S12. Task-based fMRI ROI Analyses across Both Hemispheres Using Thresholds Adjusted for Bilateral ROI Definition.**

(A-D) Plots illustrate fMRI responses to painful and neutral conditions for both monkey and control object stimuli in the insula (A), SI (B), IPL (C), and PM (D), presented as mean ± SEM. Where necessary, statistical thresholds were relaxed to define bilateral ROIs. Responses from both hemispheres were combined for analysis. Circular, cross, and diamond markers represent the results of monkeys K, M, and P, respectively. Black asterisks indicate a significant difference between painful and neutral conditions, while red asterisks denote a significant interaction effect between Category (monkey and object) and Condition (painful and neutral). *, $p < 0.05$; ***, $p < 0.001$, FDR corrected.

### Supplementary Tables

**Table S1. Anatomical Regions and Corresponding CHARM Atlas Levels Used to Define ROIs.**

| ROI name | CHARM level | CHARM Region Name |
| --- | --- | --- |
| ACC | 4 | Area 24, MCC, area 32 |
| Insula | 4 | Ins/Pi |
| SI | 4 | SI |
| IPL | 4 | Area_7_in_IPL |
| PM | 4 | PM |
| Caudal_vlPFC | 4 | Caudal_vlPFC |
| Lat_belt | 4 | Lat_belt |
| STGc | 4 | STGc |
| STSf | 4 | STSf |
| V2 | 4 | V2 |
| V4 | 4 | V4 |

**Table S2. Locations of Pain Empathy–Related ROIs at the Individual and Group Levels.**

| Region | Macaque | Cluster center-of-mass coordinates (mm) and volumes ($mm^3$) | |
| --- | --- | --- | --- |
| | | L | R |
| ACC | Monkey K | (0.375, -15.000, 28.500) \| 20.480 | |
| | Monkey M | (1.375, -24.500, 28.750) \| 57.344 | |
| | Monkey P | (0.375, -22.000, 24.750) \| 20.480 | |
| | Group-level | (1.625, -22.250, 26.500) \| 8.192 | |
| Insula | Monkey K | (18.875, -13.000, 15.250) \| 40.960 | (-20.125, -14.750, 16.750) \| 12.288[^] |
| | Monkey M | | (-18.375, -17.500, 17.750) \| 8.192 |
| | Monkey P | | (-18.375, -20.000, 17.750) \| 8.192 |
| | Group-level | (19.875, -14.250, 15.250) \| 4.096[#] | (-18.375, -12.750, 15.250) \| 12.288 |
| SI | Monkey K | (12.875, -7.000, 33.750) \| 8.192 | (-17.875, -12.250, 27.250) \| 16.384 |
| | Monkey M | (5.875, -0.500, 36.000) \| 61.440 | (-12.875, -5.000, 35.750) \| 28.672 |
| | Monkey P | | (-19.625, -14.500, 23.250) \| 36.864 |
| | Group-level | (7.125, -0.750, 36.000) \| 12.288 | (-8.625, -4.750, 32.750) \| 4.096 |
| IPL | Monkey K | (18.625, 4.000, 27.000) \| 24.576 | (-21.625, -4.750, 24.500) \| 20.480 |
| | Monkey M | (13.125, 5.000, 29.250) \| 12.288 | (-22.875, -4.000, 28.000) \| 61.440 |
| | Monkey P | (20.875, -7.000, 21.000) \| 8.192 | (-24.875, -7.000, 27.500) \| 8.192 |
| | Group-level | (22.625, -4.250, 28.000) \| 12.288 | (-19.875, 0.250, 31.500) \| 4.096 |
| PM | Monkey K | (23.125, -25.500, 21.000) \| 8.192 | (-17.875, -16.000, 30.250) \| 12.288[^] |
| | Monkey M | (4.625, -27.000, 35.500) \| 49.152 | (-11.375, -19.750, 33.500) \| 40.960 |
| | Monkey P | (18.875, -23.000, 23.500) \| 24.576 | (-24.875, -23.000, 23.500) \| 32.768 |
| | Group-level | (18.125, -22.750, 23.750) \| 16.384 | (-18.375, -16.750, 32.000) \| 8.192 |
| caudal_vlPFC | Monkey K | (16.625, -24.750, 26.000) \| 69.632 | (-17.625, -27.500, 22.500) \| 16.384 |

<table>
<tr><td rowspan="2"></td><td>Monkey M</td><td>(16.375, -24.000, 22.750) | 12.288</td><td>(-18.625, -29.250, 27.000) | 49.152</td></tr>
<tr><td>Monkey P</td><td></td><td>(-19.875, -30.250, 24.000) | 8.192</td></tr>
<tr><td rowspan="3">Lat_belt</td><td>Monkey K</td><td>(23.125, -14.250, 14.250) | 12.288$^{\wedge}$</td><td>(-23.125, -9.000, 19.000) | 8.192</td></tr>
<tr><td>Monkey M</td><td></td><td>(-26.375, -12.750, 16.000) | 8.192</td></tr>
<tr><td>Monkey P</td><td>(23.625, -3.500, 22.500) | 16.384</td><td>(-24.125, -12.750, 15.250) | 8.192</td></tr>
<tr><td rowspan="3">STSf</td><td>Monkey K</td><td>(19.375, -11.500, 7.750) | 65.536</td><td>(-16.875, -18.500, 4.500) | 12.288</td></tr>
<tr><td>Monkey M</td><td>(17.625, -11.000, 9.750) | 28.672</td><td>(-20.375, -1.250, 14.250) | 86.016</td></tr>
<tr><td>Monkey P</td><td>(20.875, -5.000, 11.500) | 28.672</td><td></td></tr>
<tr><td rowspan="3">STGc</td><td>Monkey K</td><td>(18.875, 2.750, 25.750) | 40.960$^{\wedge}$</td><td>(-18.375, 4.000, 24.750) | 8.192$^{\wedge}$</td></tr>
<tr><td>Monkey M</td><td>(26.375, -8.000, 16.000) | 8.192</td><td>(-27.875, -4.000, 20.750) | 16.384</td></tr>
<tr><td>Monkey P</td><td>(28.125, -4.000, 20.750) | 8.192</td><td></td></tr>
<tr><td rowspan="3">V2</td><td>Monkey K</td><td>(20.375, 10.750, 22.250) | 286.720</td><td>(-18.625, 12.000, 22.250) | 425.984</td></tr>
<tr><td>Monkey M</td><td>(11.875, 15.750, 8.000) | 106.496</td><td>(-20.875, 12.000, 12.250) | 454.656</td></tr>
<tr><td>Monkey P</td><td>(12.625, 15.250, 27.750) | 53.248</td><td>(-11.875, 15.250, 27.500) | 106.496</td></tr>
<tr><td rowspan="3">V4</td><td>Monkey K</td><td>(22.875, 4.750, 22.000) | 258.048</td><td>(-22.625, 5.750, 22.750) | 278.528</td></tr>
<tr><td>Monkey M</td><td>(25.125, 3.000, 14.250) | 135.168</td><td>(-24.875, 3.750, 13.000) | 282.624</td></tr>
<tr><td>Monkey P</td><td>(25.375, 4.750, 19.250) | 73.728</td><td>(-24.125, 5.500, 21.000) | 65.536</td></tr>
</table>

Note: Regions of interest (ROIs) were defined using subject-specific statistical thresholds to accommodate inter-individual differences in signal quality (Monkey K: $p < 0.001$; Monkeys M and P: $p < 0.05$). Group-level ROI localization was based on overlapping activation maps, using the thresholds described in Materials and Methods. For the ACC, a single activation coordinate was used to define bilateral connectivity ROIs. ^, for Monkey K, adjusted thresholds were applied for the right insula, right premotor cortex, left and right caudal superior temporal gyrus ($p < 0.01$), and for the left lateral belt region ($p < 0.05$). #, a slightly more liberal threshold was used ($p < 0.06$).

**Table S3. ROI statistics for the nine macaque regions with a significant Category × Condition interaction**

| ROI | Category × Condition | | Conspecific painful − neutral | | Object painful − neutral | |
|---|---|---|---|---|---|---|
| | **t** | **pFDR** | **t** | **pFDR** | **t** | **pFDR** |
| ACC | 4.304 | < 0.001 | 6.068 | < 0.001 | −0.040 | 0.999 |
| Insula | 2.513 | 0.015 | 3.568 | < 0.001 | 0.002 | 0.999 |
| SI | 6.297 | < 0.001 | 5.995 | < 0.001 | −2.939 | 0.012 |
| IPL | 4.894 | < 0.001 | 4.774 | < 0.001 | −2.169 | 0.083 |
| PM | 3.862 | < 0.001 | 3.639 | < 0.001 | −1.839 | 0.145 |
| caudal_vlPFC | 2.886 | 0.006 | 5.195 | < 0.001 | 1.098 | 0.428 |
| lat_belt | 2.802 | 0.007 | 2.789 | 0.005 | −1.187 | 0.428 |
| STSf | 3.846 | < 0.001 | 5.403 | < 0.001 | −0.055 | 0.999 |
| V2 | 3.783 | < 0.001 | 9.256 | < 0.001 | 3.882 | < 0.001 |

Note: The interaction contrast was (monkey_painful − monkey_neutral) − (control_painful − control_neutral). Positive interaction t values indicate a larger painful–neutral response difference for conspecifics than for objects. Positive and negative t values for the simple contrasts indicate higher and lower responses to painful than neutral stimuli, respectively. All $p$ values are FDR corrected.

The table reports the nine ROIs with significant interactions. STGc and V4 did not show significant interactions. Anatomical labels and individual-macaque locations for all 11 identified regions are given in Tables S1 and S2.

Abbreviations: ACC, anterior cingulate cortex; SI, primary somatosensory cortex; IPL, inferior parietal lobule; PM, premotor cortex; caudal_vlPFC, caudal ventrolateral prefrontal cortex; lat_belt, lateral belt areas; STSf, fundus of the superior temporal sulcus; STGc, caudal superior temporal gyrus; V2 and V4, visual areas 2 and 4.

**Table S4. Human Pain-empathy Studies Included in the Meta-analysis.**

| Study | Task | Stimuli/Condition | Effect | Contrast | Participants | N | Data Location |
|---|---|---|---|---|---|---|---|
| 1. Morrison et al., 2004, Cognitive, Affective, & Behavioral Neuroscience | Observation (excluding data from experiencing Pain) | Syringe penetrating/Q-tip touching the hand | Hands | Painful stimuli > neutral stimuli | Healthy subjects | 14 | Table 1 |
| 2. Cheng et al., 2007, Current Biology | Performing the non-related task, how many stops they had seen in the stimuli at the end of each run | Acupuncture needle penetrating/ Q-tip touching | Body parts (i.e., mouth, hands, feet) | Painful stimuli > neutral stimuli | Healthy subjects with and without experience in acupuncture; only data from the subjects with no acupuncture experience were used | 14 | Table S3 |
| 3. Costantini et al., 2008, European Journal of Neuroscience | Observation | Syringe penetrating/Q-tip touching the hand/object | Hands | Any of the stimuli > the respective static stimuli | Healthy subjects | 13 | Table 1 |
| 4. Danziger et al., 2009, Neuron | Observation | Body parts in painful/neutral situations | Body parts (e.g., hands) | Painful stimuli > neutral stimuli in control groups | Healthy subjects and patients with congenital insensitivity to pain; only data from the healthy controls were included | 13 | Table 2 |

| | | | | | | | |
|---|---|---|---|---|---|---|---|
| 5. Ushida et al., 2008, Neuroscience Letters | Observation | Syringe penetrating the hand; static hand | Hands | Painful stimuli > static stimuli | Healthy participants who experienced or did not experience pain before the experiment; only data from the participants who did not experience pain beforehand were used | 15 | Table 1 |
| 6. Akitsuki and Decety, 2009, NeuroImage | Observation | Body parts in painful/neutral situations | Body parts (i.e., hands, feet) | Painful stimuli > neutral stimuli | Healthy subjects | 26 | Table 1 |
| 7. Cheng et al., 2010, NeuroImage | Observation with the perspective of self/loved one/stranger; only data from the perspective of the stranger were used | Body parts in painful/neutral situations | Body parts (i.e., hands, feet) | Painful stimuli > neutral stimuli | Healthy subjects | 36 | Table S1 |
| 8. Corradi-Dell’Acqua et al., 2011, The Journal of | Performing the non-related handedness task | Hands in painful/neutral situations | Hands | Painful stimuli > neutral stimuli | Healthy subjects | 28 | Table 2. |

| | | | | | | | |
|---|---|---|---|---|---|---|---|
| Neuroscience | | | | | | | |
| 9. Azevedo et al., 2013, Human Brain Mapping | Observation | Syringe penetrating/Q-tip touching the hand of white/black/purple color | Hands | All kinds of painful stimuli > neutral stimuli | Healthy subjects | 27 | Table 2 |
| 10. Fan et al., 2013, Social Cognitive and Affective Neuroscience | Observation | Body parts in painful/neutral situations | Body parts (i.e., hands, feet) | Painful stimuli > neutral stimuli | Healthy subjects and patients with autism spectrum disorder; only data from the healthy controls were used | 21 | Table S3 |
| 11. Gu et al., 2013, Cerebral Cortex | Performing the non-related body part identification/laterality identification task | Body parts in painful/neutral situations | Body parts (i.e., hands, feet) | Painful stimuli > neutral stimuli | Healthy subjects | 18 | Table S4 |
| 12. Morrison et al., 2013, Human Brain Mapping | Performing the non-related task, whether the action is appropriate or not | Hands in painful/neutral situations | Hands | Painful stimuli > neutral stimuli | Healthy subjects | 14 | Table 1 |

| | | | | | | | |
|---|---|---|---|---|---|---|---|
| 13. Noll-hussong et al., 2013, Psychosomatic Medicine | Observation | Body parts in painful/neutral situations | Body parts (i.e., hands, feet) | Painful stimuli > baseline | Healthy subjects and patients with chronic pain disorder; only data from the healthy controls were used | 19 | Table 3 |
| 14. Fujino et al., 2014, Journal of Affective Disorders | Performing the non-related task, press a button when each stimuli appeared | Syringe penetrating the hand; static hand | Hands | Painful stimuli > neutral stimuli | Healthy subjects and patients with major depressive disorder; only data from the healthy controls were used | 11 | Table 2 |
| 15. Bos et al., 2015, Neuroimage | Observation | Syringe penetrating/Q-tip touching the hand of white/black/purple color | Hands | All kinds of painful stimuli > neutral stimuli | Healthy subjects in the placebo and oxytocin sessions; only data from the placebo session were included | 24 | Table 1 |
| 16. Gao et al., 2017, Frontiers in Psychology | Observation (including 17 stimulus-response trials, in which participants need to judge whether the | Body parts in painful/neutral situations | Body parts (i.e., hands, forearms, or feet) | Painful stimuli > neutral stimuli | Healthy subjects with high and low video game previous-exposure groups | 40 | Table 1 |

| | | | | | | | |
|---|---|---|---|---|---|---|---|
| | stimuli are painful or not) | | | | | | |
| 17. Qiao-Tasserit et al., 2018, Neuropsychologia | Performing the non-related handedness task | Hands in painful/neutral situations | Hands | Painful stimuli > neutral stimuli | Healthy subjects | 24 | Table 2 |
| 18. Vaughn et al., 2018, Frontiers in Human Neuroscience | Observation | Syringe penetrating/Q-tip touching the hand | Hands | Painful stimuli > neutral stimuli | Healthy subjects | 105 | Table S1 |
| 19. Christov-Moore and Iacoboni, 2019, Brain Structure and Function | Observation | Syringe penetrating/Q-tip touching the hand | Hands | Painful stimuli > neutral stimuli | Healthy subjects | 70 | Table S1 |
| 20. Ionta et al., 2020, Cortex | Observation | Syringe penetrating/the back of the syringe touching the human adult hand, human baby hand, anterior leg of a dog puppy, anthropomorphic robotic hand | Hands | Any of the stimuli > the respective static stimuli | Healthy subjects | 14 | Table 2 |

| | | | | | | | |
|---|---|---|---|---|---|---|---|
| 21. Corradi-Dell'Acqua et al., 2023, Human Brain Mapping | Performing the non-related handedness task | Hands in painful/neutral situations | Hands | Painful stimuli > neutral stimuli | Healthy subjects with and without medical experience; only data from the subjects with no prior medical experience were used | 43 | Table S2 |
| 22. Lindberg et al., 2024, JAMA Network Open | Observation | Syringe penetrating/Q-tip touching the hand | Hands | Painful stimuli > neutral stimuli | Healthy subjects and patients with behavioral variant frontotemporal dementia; only data from the healthy controls were used | 28 | Table 2 |

**Table S5. Brain Regions Associated with Pain Empathy for Body-Related Stimuli Identified in Meta-Analysis.**

| Cluster | Cluster Size ($mm^3$) | Peak MNI Coordinates (x, y, z) | | | Anatomical Region | Brodmann Area |
|---|---|---|---|---|---|---|
| 1 | 4768 | 62 | -20 | 32 | Right Postcentral Gyrus | 2 |
| 2 | 3936 | -58 | -24 | 36 | Left Inferior Parietal Lobule | 40 |
| 3 | 1528 | -40 | -2 | -6 | Left Insula | 13 |
| | | -38 | 12 | -2 | Left Claustrum | N/A |
| 4 | 1384 | -44 | -70 | 0 | Left Inferior Temporal Gyrus | 37 |
| | | -46 | -64 | -10 | Left Fusiform Gyrus | 37 |
| 5 | 1368 | 32 | -52 | 56 | Right Precuneus | 7 |
| 6 | 1288 | -2 | 4 | 30 | Left Cingulate Gyrus | 24 |
| 7 | 1072 | 34 | -92 | -2 | Right Inferior Occipital Gyrus | 18 |
| 8 | 1000 | -60 | 8 | 28 | Left Precentral Gyrus | 6 |
| | | -54 | 4 | 38 | Left Precentral Gyrus | 6 |

**Table S6. Resting-state fMRI Acquisition Parameters in Awake Monkeys.**

| Monkey ID | Type of Signal | Voxel Size (isotropic, mm) | FOV ($mm^2$) | Number of Slices | TE (ms) | TR (s) | FA (°) | Number of Volumes | Number of Runs |
|---|---|---|---|---|---|---|---|---|---|
| K | MION | 1.5 | 129 × 129 | 48 | 17 | 2.5 | 90 | 164 | 3 |
| M[a] | MION | 1.5 | 129 × 129 | 48 | 17 | 2.5 | 90 | 164 | 3 |
| Q | MION | 1.5 | 129 × 129 | 48 | 17 | 2.5 | 90 | 164 | 3 |
| B | MION | 1.5 | 129 × 129 | 48 | 17 | 2.5 | 90 | 186 | 3 |
| J | MION | 1.5 | 129 × 129 | 48 | 17 | 2.5 | 90 | 186 | 3 |
| N[a] | MION | 1.5 | 129 × 129 | 48 | 17 | 2.5 | 90 | 186 | 3 |
| X | MION | 1.5 | 129 × 129 | 48 | 17 | 2.5 | 90 | 500 | 1 |
| D | MION | 1.6 | 128 × 128 | 43 | 17 | 2.0 | 90 | 250 | 2 |
| M[a] | BOLD | 1.5 | 129 × 129 | 51 | 28 | 3.0 | 90 | 250 | 2 |
| N[a] | BOLD | 1.5 | 129 × 129 | 51 | 28 | 3.0 | 90 | 250 | 2 |
| P | BOLD | 1.5 | 129 × 129 | 51 | 28 | 3.0 | 90 | 250 | 2 |

[a] Rs-fMRI data were acquired using both MION and BOLD signals in these subjects. For the group-level analyses, the BOLD data were employed.

### Supplementary Movies

**Movies S1–S4. Representative macaque and control object stimuli in the painful and neutral conditions.** The macaque clips show the arm of Monkey M. In all four clips, the apparent needle penetration occurs approximately 1.5 s after video onset.

**Movie S1. Macaque stimulus in the painful condition.** The needle appears to penetrate Monkey M’s arm.

**Movie S2. Macaque stimulus in the neutral condition.** The needle appears to penetrate a blank area adjacent to Monkey M’s arm.

**Movie S3. Control object stimulus in the painful condition.** The needle appears to penetrate the arm-shaped control object.

**Movie S4. Control object stimulus in the neutral condition.** The needle appears to penetrate a blank area adjacent to the arm-shaped control object.

32. Li, Y., et al., *Probing the role of the right inferior frontal gyrus during Pain-Related*

*empathy processing: Evidence from fMRI and TMS.* Hum Brain Mapp, 2021. **42**(5): p. 1518-1531.

42. Leibovici, D.G. and S.M. Smith. *Comparing groups of subjects in fMRI studies : a review of the GLM approach*. 2001.

49. Xia, M., J. Wang, and Y. He, *BrainNet Viewer: A Network Visualization Tool for Human Brain Connectomics.* PLoS ONE, 2013. **8**(7).
50. Lancaster, J.L., et al., *Automated Talairach atlas labels for functional brain mapping.* Hum Brain Mapp, 2000. **10**(3): p. 120-31.
51. Glasser, M.F., et al., *The minimal preprocessing pipelines for the Human Connectome Project.* NeuroImage, 2013. **80**: p. 105-124.
52. Van Essen, D.C., et al., *The WU-Minn Human Connectome Project: An overview.* NeuroImage, 2013. **80**: p. 62-79.
53. Andersson, J.L.R., S. Skare, and J. Ashburner, *How to correct susceptibility distortions in spin-echo echo-planar images: application to diffusion tensor imaging.* NeuroImage, 2003. **20**(2): p. 870-888.
54. Smith, S.M., et al., *Advances in functional and structural MR image analysis and implementation as FSL.* NeuroImage, 2004. **23**: p. S208-S219.
55. Andersson, J.L.R. and S.N. Sotiropoulos, *An integrated approach to correction for off-resonance effects and subject movement in diffusion MR imaging.* NeuroImage, 2016. **125**: p. 1063-1078.
56. Tournier, J.D., F. Calamante, and A. Connelly, *Robust determination of the fibre orientation distribution in diffusion MRI: Non-negativity constrained super-resolved spherical deconvolution.* NeuroImage, 2007. **35**(4): p. 1459-1472.
57. Behrens, T.E.J., et al., *Non-invasive mapping of connections between human thalamus and cortex using diffusion imaging.* Nature Neuroscience, 2003. **6**(7): p. 750-757.
58. Parker, G.J. and D.C. Alexander, *Probabilistic anatomical connectivity derived from the microscopic persistent angular structure of cerebral tissue.* Philos Trans R Soc Lond B Biol Sci, 2005. **360**(1457): p. 893-902.
59. Smith, R.E., et al., *Anatomically-constrained tractography: Improved diffusion MRI streamlines tractography through effective use of anatomical information.* NeuroImage, 2012. **62**(3): p. 1924-1938.
60. Smith, R.E., et al., *SIFT2: Enabling dense quantitative assessment of brain white matter connectivity using streamlines tractography.* NeuroImage, 2015. **119**: p. 338-351.
61. Smith, R., et al., *Quantitative streamlines tractography: methods and inter-subject normalisation.* Aperture Neuro, 2022: p. 1-25.
62. Miranda-Dominguez, O., et al., *Bridging the gap between the human and macaque connectome: a quantitative comparison of global interspecies structure-function relationships and network topology.* J Neurosci, 2014. **34**(16): p. 5552-63.
63. Zhang, S., et al., *Species -shared and -unique gyral peaks on human and macaque*

*brains.* eLife, 2024. **12**.

64. Hagberg, A., P.J. Swart, and D.A. Schult, *Exploring network structure, dynamics, and function using NetworkX*. 2008, Los Alamos National Laboratory (LANL).

65. Baum, G.L., et al., *Development of structure-function coupling in human brain networks during youth.* Proc Natl Acad Sci U S A, 2020. **117**(1): p. 771-778.
